# Sex Specific Role for Neuronal Brevican in Aversion Resistant Ethanol Consumption

**DOI:** 10.64898/2026.12.03.770909

**Authors:** Samuel H. Sheats, Hu Chen, Emily Legge, Carly B. Fabian, Jonathas Almeida, Alexia L. Zylko, Max E. Joffe, Carolyn Ferguson, Gregg E. Homanics, Amy W. Lasek

## Abstract

**BACKGROUND:** Persistent alcohol drinking despite negative consequences is a hallmark of alcohol use disorder that is driven, in part, by the anterior insular cortex. Extracellular matrix structures called perineuronal nets (PNNs) accumulate in the anterior insula after chronic binge ethanol drinking and promote aversion-resistant ethanol consumption in mice. The individual PNN components contributing to aversion-resistant ethanol consumption are not known. Brevican (BCAN) is a PNN protein that regulates addictive behaviors and is expressed by parvalbumin (PV)-expressing inhibitory neurons and glia.

**METHODS:** We generated *Bcan* floxed mice to selectively deplete BCAN in PV neurons, astrocytes or anterior insula neurons, and tested mice for binge ethanol intake and aversion-resistant ethanol consumption. We also evaluated PNNs, PV immunoreactivity, PV neuron activity, and excitatory and inhibitory synapse density on PV neurons in the anterior insula of male and female *Bcan* PV knockout mice.

**RESULTS:** We found that male, but not female, mice with *Bcan* knockout in PV or anterior insula neurons drank less in the aversion-resistant ethanol consumption test. *Bcan* knockout in PV or anterior insula neurons had no effect on binge ethanol consumption, and *Bcan* knockout in astrocytes had no effect on ethanol consumption in either test. We also discovered that *Bcan* knockout in PV neurons resulted in reduced PV immunoreactivity and excitatory presynaptic inputs onto PNN-enveloped PV interneurons.

**CONCLUSION:** These results indicate that BCAN expressed by PV neurons is important for maintaining excitatory synapses on anterior insular PV neurons and has a sex-specific role in the anterior insula in inflexible ethanol consumption.

## INTRODUCTION

Alcohol use disorder (AUD) is characterized by an inability to reduce alcohol consumption despite negative physical, cognitive and social outcomes (1). Individuals who engage in chronic alcohol consumption are at higher risk of developing AUD (2, 3). Alcohol (ethanol), like other misused drugs, alters synaptic plasticity in cortical and subcortical regions (4–8), associated with the formation and persistence of maladaptive behaviors. One structure involved in synapse stabilization is the perineuronal net (PNN), a specialized form of the extracellular matrix (ECM) that preferentially surrounds the soma and proximal dendrites of fast-spiking parvalbumin (PV)-expressing interneurons (9). PNNs tightly control excitatory/inhibitory balance and γ oscillations associated with cognition (10–12). PNNs both accumulate and degrade in response to drugs such as ethanol (13, 14), resulting in alterations in PNN-enclosed synapses (8, 15).

Chronic ethanol exposure results in PNN degradation on PV neurons in the mouse striatum and hippocampus (8, 16); in contrast, PNNs accumulate in the prefrontal, orbitofrontal and anterior insular cortex (AIC) following chronic ethanol exposure in mice and rats (15, 17–20). These cortical regions are important for risk evaluation, behavioral flexibility and compulsive ethanol drinking (21–28). In humans, PNNs are increased in the postmortem hippocampus and prefrontal cortex of individuals diagnosed with poly substance use disorder (including alcohol) and AUD, respectively (29, 30), providing translational evidence that chronic misuse of ethanol may stabilize synapses in cortical regions and promote behavioral inflexibility. Enzymatic disruption of the ECM in the AIC of male mice resulted in reduced aversion-resistant ethanol consumption (AREC), an inflexible behavior that models compulsive drinking by adding quinine to ethanol and testing whether mice persist in ethanol drinking despite the bitter taste (31–33). Although these studies implicated AIC PNNs in promoting inflexible alcohol consumption, other types of brain ECM in regulating this behavior can’t be discounted because local enzymatic degradation is not selective for PNNs. These studies also did not identify the specific ECM components and their cellular sources involved in this behavior.

PNNs are primarily composed of a hyaluronan backbone and chondroitin sulfate proteoglycans (CSPGs), accompanied by link proteins and tenascins (9). Brevican (BCAN), a CSPG associated with PNNs, is of particular interest as it regulates the activity of, and stabilizes excitatory synapses on, PV neurons (34, 35). Depleting *Bcan* in PV neurons in the hippocampus, nucleus accumbens or brainstem reduced excitatory neurotransmission and the number of excitatory presynaptic terminals on PV neurons (34–36). BCAN, along with other PNN-enriched CSPGs such as aggrecan and phosphacan, is upregulated in the mouse AIC following chronic binge drinking (20). These studies suggest that BCAN may regulate PV neuron function, synapse structure and PNN integrity in the AIC, thus promoting inflexible alcohol drinking.

BCAN is produced by PV neurons, astrocytes and oligodendrocyte precursor cells (37). Here, we investigated the cell type-selective role of BCAN in ethanol consumption by conditional knockout of *Bcan* in PV interneurons and astrocytes. To establish an anatomical site for BCAN function in ethanol consumption, we also depleted *Bcan* specifically in AIC neurons. Finally, we determined the effects of *Bcan* PV neuron deletion on AIC PNNs, PV immunoreactivity and synaptic inputs onto PV neurons. These studies show that BCAN expressed by PV neurons stabilizes excitatory synapses and contributes to inflexible alcohol drinking.

## METHODS AND MATERIALS

### Animals

To knockout *Bcan* in PV neurons, Pvalb-IRES-Cre breeders (B6.129P2-*Pvalb^tm1(cre)Arbr^*/J; JAX strain #017320) were purchased from the Jackson Laboratory and crossed to *Bcan* floxed mice (B6-*Bcan^tm1Geh^*/J; see below for mouse line creation) to generate *Bcan* PV knockout (*Bcan*^PVKO^, Cre+) and *Bcan* floxed controls (Cre-). To knockout *Bcan* in astrocytes, Aldh1l1-Cre/ERT2 (B6N.FVB-Tg [Aldh1l1-cre/ERT2]1Khakh/J, JAX strain #031008) (30) breeders were purchased from the Jackson Laboratory and backcrossed 3 generations to C57BL/6J before breeding to *Bcan* floxed mice to generate *Bcan* astrocyte KO (*Bcan*^aKO^, Cre+) and *Bcan* floxed controls (Cre-). Mice were treated i.p. with 75 mg/kg tamoxifen (MilliporeSigma) in corn oil once daily for 5 days at 7 weeks of age to induce Cre/ERT2 activity. Mice were genotyped by Transnetyx (Cordova, TN). Mice (2-4 months old) were group-housed (2-5 mice/cage) and maintained under a 12h:12h light/dark cycle (lights on at 7 a.m.), except during the ethanol drinking procedures described below. Standard mouse chow (Teklad 7012) and water were given *ad libitum*. All procedures were approved by the Virginia Commonwealth University Institutional Animal Care and Use Committee.

### Generation of *Bcan* floxed mice

CRISPR/Cas9 gene editing was used to create *Bcan* floxed mice on an inbred C57BL/6J genetic background by inserting loxP sites into introns 2 and 4. CRISPOR (38) was used to identify gRNA target sites (Table S1 and Fig.1), which were used to create Alt-R CRISPR-Cas9 crRNAs (IDT DNA). crRNAs were individually hybridized to Alt-R CRISPR-Cas9 tracrRNA (IDT DNA) to produce gRNAs. Genotyping primers, gRNA target sites and gene editing repair templates are in Table S1. CRISPR gene editing followed procedures described previously (39), except that a CUY21 Edit II Pulse Generator (BEX CO, Inc.) was used for electroporation. Additional details are in Supplementary Methods.

**Figure 1.**
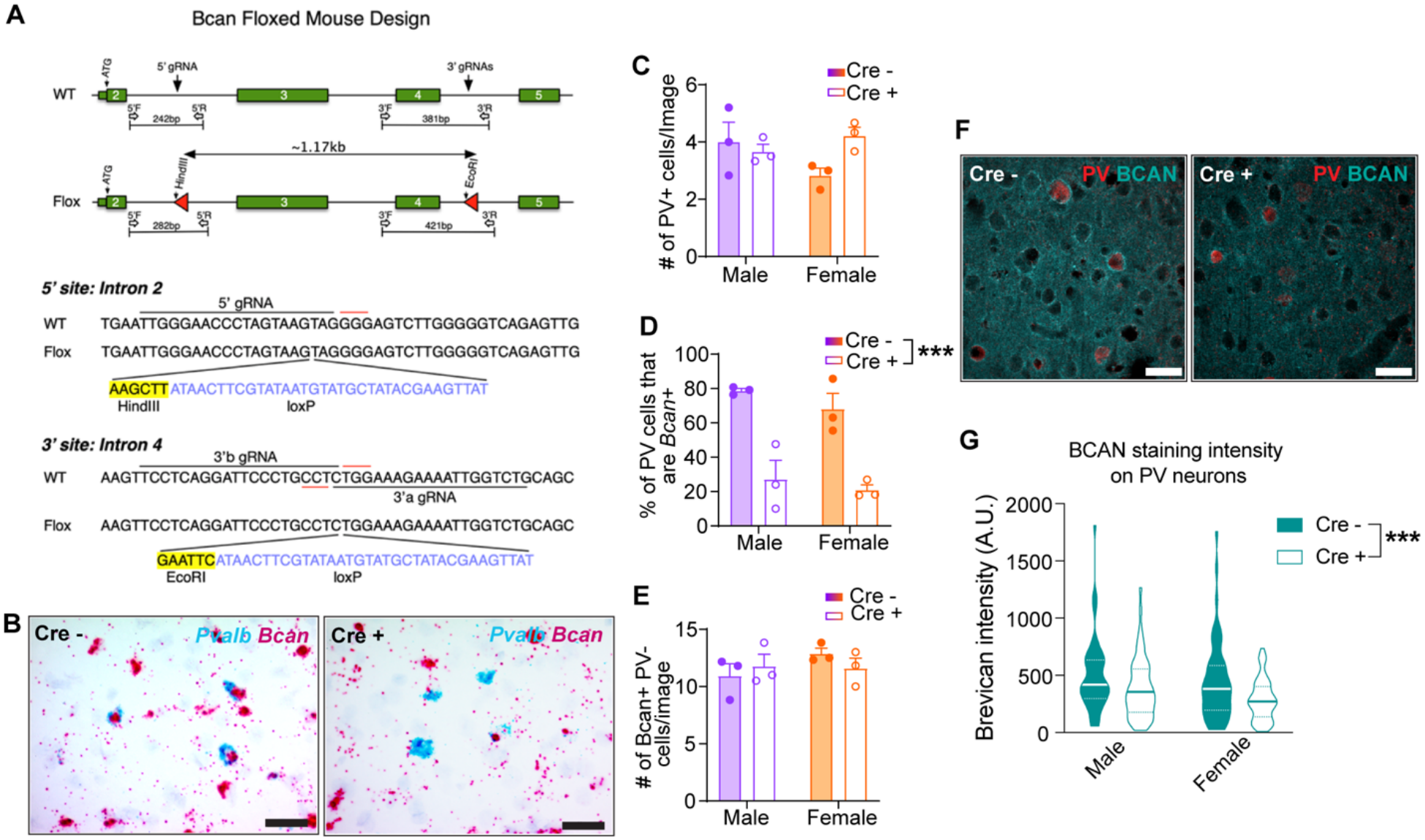
Generation and validation of *Bcan*^PVKO^ mice. (**A**) Top: wildtype (WT) and floxed *Bcan* loci. Shown are exons 2-5 (numbered green boxes), translation start site (ATG), 5’ and 3’ gRNA binding sites, PCR genotyping primers and amplicon sizes, restriction enzyme sites, and loxP sites (red triangles). Bottom: DNA sequence of the WT and floxed alleles for the 5’ and 3’ loxP insertion sites. gRNA binding sites (black lines) and associated protospacer adjacent motifs (red lines) are displayed on the WT sequences. (**B**) Representative images of BaseScope^TM^ assay with *Pvalb* and *Bcan* probes in *Bcan* floxed (Cre-) and *Pvalb*-IRES-Cre; *Bcan* floxed (Cre+) mice. *Pvalb* is pink and *Bcan* is blue. Scale bar, 20 μm. (**C-E**) Cell counts from BaseScope^TM^ images (6 sections/mouse from n=3 mice/group). Each data point is the average/image from an individual mouse. (**C**) Number of *Pvalb* (PV)+ cells per image. (**D**) % of PV+ cells that were *Bcan*+. ***main genotype effect by two-way ANOVA, F_(1,8)_=45.81, *p*< 0.0001. (**E**) Number of *Bcan*+, PV- cells/image. (**F**) Representative images of fluorescence immunostaining of BCAN (teal) and PV (red). Scale bar, 20 μm. (**G**) Violin plot of BCAN staining intensity on individual PV neurons (n=53-55 neurons/group from 4 mice/group). ***main genotype effect by two-way ANOVA, F_(1, 208)_=11.54, *p*=0.0008. Data are shown as the mean +/- SEM, or median and quartiles for violin plot.

### BaseScope^TM^ *in situ* hybridization

Frozen brains were cut into 10 μm sections using a cryostat, mounted onto slides and stored at −80°C until processing. Probes to *Pvalb* (BA-Mm-Pvalb-E2E3-C1, cat# 712851) and *Bcan* (BA-Mm-Bcan-3zz-st-C2, cat# 1895811-C2) were hybridized, amplified and detected using the BaseScope Duplex Assay^TM^ kit (Advanced Cell Diagnostics) according to the manufacturer’s instructions. Slides were counterstained with hematoxylin. Brightfield images of the AIC were acquired at 40X magnification using an Axioscope A1 microscope (Zeiss) equipped with a CCD camera. *Pvalb* and *Bcan* positive cells were counted manually by an investigator blinded to genotype from 6 sections per mouse and 3 mice per sex and genotype. Data are presented as the average number of cells or the percentage of *Pvalb*+; *Bcan* + cells from each mouse.

### Ethanol consumption tests

Mice underwent a modified drinking in the dark (DID) binge drinking procedure in their home cages in a reverse dark/light cycle room (lights off at 10 am and on at 10 pm) for three weeks (20). Mice were acclimated to the reverse dark/light cycle for two weeks prior to DID and individually housed at least 3 days before DID. Each mouse was given access to a single 10 ml sipper tube containing 15% ethanol (v/v), 3 h into the dark cycle, for 4 h on Mon-Thurs. On Fri-Sun, mice were not given ethanol. DID sessions resumed on Mon for a total of 3 weeks and mice were weighed weekly on Mon. In the fourth week, mice were given a two-bottle choice drinking procedure to test aversion-resistant ethanol consumption (AREC), with one bottle containing water and one containing a solution of 15% ethanol and quinine, for four hours. Each day, the quinine concentration quinine was increased (0, 0.25, 0.5, 0.75 and 1 mM). Bottle placement was alternated each day to account for side preference. Ethanol consumption was calculated as g ethanol/kg mouse body weight and ethanol preference as ml ethanol/ml total fluid.

### Fluorescence immunostaining

Mice were perfused with 4% paraformaldehyde (PFA). Brains were removed and post-fixed in PFA followed by cryoprotection in sucrose. Brain slices (40 μm) were obtained using a cryostat. Immunostaining on free-floating sections was performed as described previously (31, 40). Antibodies and *Wisteria floribunda* agglutinin (WFA) for PNN staining are in Table 1.

**Table 1.** Antibodies and reagents used for fluorescence staining.

| **Antibody or reagent** | **Host Species** | **Vendor** | **Catalog number** | **Dilution** |
|---|---|---|---|---|
| Biotinylated *Wisteria floribunda* agglutinin (WFA) | N/A | Vector Laboratories | B-1355-2 | 1:1000 |
| Parvalbumin (PV) | mouse | Synaptic Systems | 195011 | 1:1000 |
| VGLUT1 | rabbit | Synaptic Systems | 135308 | 1:1000 |
| VGAT | guinea pig | Synaptic Systems | 131308 | 1:500 |
| Brevican (BCAN) | rabbit | Abcam | 285162 | 1:1000 |
| Streptavidin DyLight<sup>TM</sup> 488 | N/A | Vector Laboratories | SA-5488-1 | 1:1000 |
| Anti-mouse IgG Alexa Fluor<sup>TM</sup> 594 | donkey | ThermoFisher | A-21203 | 1:1000 |
| Anti-rabbit IgG Alexa Fluor<sup>TM</sup> 647 | donkey | ThermoFisher | A-31573 | 1:1000 |
| Anti-guinea pig IgG DyLight<sup>TM</sup> 405 | donkey | Jackson ImmunoResearch | 706-475-148 | 1:1000 |

### Microscopy and image analysis

WFA and PV images were obtained at 20x magnification using an EVOS M5000 fluorescence microscope (ThermoFisher) bilaterally from 4-6 sections/mouse (8-12 images/mouse) as described previously (40). For brevican and synapse staining, images (4-8 per mouse) were obtained using a Leica Stellaris 8 confocal microscope using a 63x magnification lens with oil immersion. Z-stack layers were taken in 0.2-micron increments. To prevent excitation and emission overlap between fluorescent antibodies while imaging, two images were taken at each Z-stack layer in an alternating fashion (405nm and 594nm, then 488nm and 647nm) and combined into a 4-channel file post-image acquisition. Images were analyzed with a custom macro script in FIJI/Image J. For each cell, the five Z-stack layers with the widest cell diameter were merged and intensity summed. Presynaptic puncta were defined as pixels found within a 2-pixel range of the cell/region of interest (∼ 0.5 microns). Data points were averages of the cell raw values for each mouse.

### Viral injections

*Bcan* floxed mice were injected bilaterally with 0.5 μL of pENN-AAV-hSyn-HI-eGFP-Cre-WPRE-SV40 (AAV-hSyn-EGFP-Cre) or pAAV-hSyn-eGFP into the AIC under ketamine and xylazine anesthesia as previously described (32), or unilaterally with 0.4 μL of pAAV-S5E2-tdTOM-nlsdTOM into the AIC with isoflurane anesthesia. Additional surgical procedure details are in Supplementary Methods. Mice recovered for 3-4 weeks before behavioral testing or euthanized for electrophysiology. pAAV-S5E2-dTom-nlsdTom was a gift from Jordane Dimidschstein (Addgene viral prep # 135630-AAV1); pENN.AAV.hSyn.HI.EGFP-Cre.WPRE.SV40 was a gift from James M. Wilson (Addgene viral prep # 105540-AAV5); pAAV-hSyn-EGFP was a gift from Bryan Roth (Addgene viral prep # 50465-AAV5).

### Ex vivo whole-cell patch clamp electrophysiology

Mice were anesthetized with isoflurane and decapitated, and acute coronal slices (300 µm) containing the AIC were prepared as previously described for PFC (7, 41). Whole-cell recordings were made at 30-32°C from putative PV cells, identified by S5E2-tdTomato fluorescence and confirmed by fast-spiking properties, using a potassium-based internal solution. After 5 min of dialysis at -80 mV, 1 s current steps (-150 to +500 pA, 25 pA increments) were applied in current clamp to determine resting membrane potential, membrane resistance, and rheobase). sEPSCs were electrically isolated at -80 mV. AMPAR-mediated events were detected in ClampFit by a template search. Full details are in Supplementary Methods.

### Statistical analysis

Data are presented as the mean ± SEM. All statistical analyses were performed using Prism software (version 10.1.1 or higher, GraphPad, San Diego, CA). Data were analyzed by two-way ANOVA for sex and genotype effects or genotype and quinine concentration effects, two-way repeated measures ANOVA for time and genotype effects, or unpaired t-tests. Sidak’s multiple comparisons tests were performed if there was a significant interaction by two-way ANOVA. Statistical test results are reported in Table S2.

## RESULTS

### Generation and validation of *Bcan*^PVKO^ mice

We generated *Bcan* floxed mice to conditionally knockout *Bcan* in specific brain cell types and regions (Figure 1A). *Bcan*^PVKO^ were generated by crossing *Bcan* floxed mice to Pvalb-IRES-Cre. We validated *Bcan*^PVKO^, by performing BaseScope^TM^ with probes to *Pvalb* and the *Bcan* floxed exons on cortical sections. Control and *Bcan*^PVKO^ did not differ in the number of *Pvalb*+ or *Bcan*+; *Pvalb*- cells; however, *Bcan*^PVKO^ had a lower percentage of *Pvalb*+; *Bcan*+ cells (Figure 1B-E). We next performed fluorescence immunostaining for PV and BCAN. BCAN staining intensity surrounding PV neurons was reduced in *Bcan*^PVKO^ mice compared with controls (Figure 1F-G). These results indicate selective deletion of *Bcan* in PV neurons and a reduction in BCAN protein surrounding PV neurons in *Bcan*^PVKO^ mice.

### Decreased AREC in male *Bcan*^PVKO^ mice

To determine the role of BCAN expressed by PV neurons in ethanol consumption, we tested *Bcan*^PVKO^ and control mice for DID for three weeks, followed by AREC in the fourth week (Figure 2A). *Bcan*^PVKO^ did not differ from controls in DID (Figure 2B, E). However, male *Bcan*^PVKO^ drank less ethanol with quinine and had reduced preference for ethanol with quinine than controls (Figure 2C, D). Ethanol-naïve mice were tested for locomotor activity in an open field and avoidance behavior in the light-dark box; there was no genotype effect in these measures (Figure S1), indicating that decreased AREC in male *Bcan*^PVKO^ was not attributed to locomotor impairment or altered anxiety-like behavior. The effect of *Bcan*^PVKO^ on AREC was specific to ethanol, as male *Bcan*^PVKO^ mice consumed comparable amounts of sucrose, sucrose with quinine, and water with quinine as control mice (Figure S1). In contrast to males, female *Bcan*^PVKO^ did not differ from controls in AREC (Figure 2F, G). However, female *Bcan*^PVKO^ mice consumed less of, and had decreased preference for, quinine in water compared with controls (Figure S1). These results indicate that male *Bcan*^PVKO^ mice display reduced AREC, while female *Bcan*^PVKO^ mice have increased sensitivity to quinine in water.

**Figure 2.**
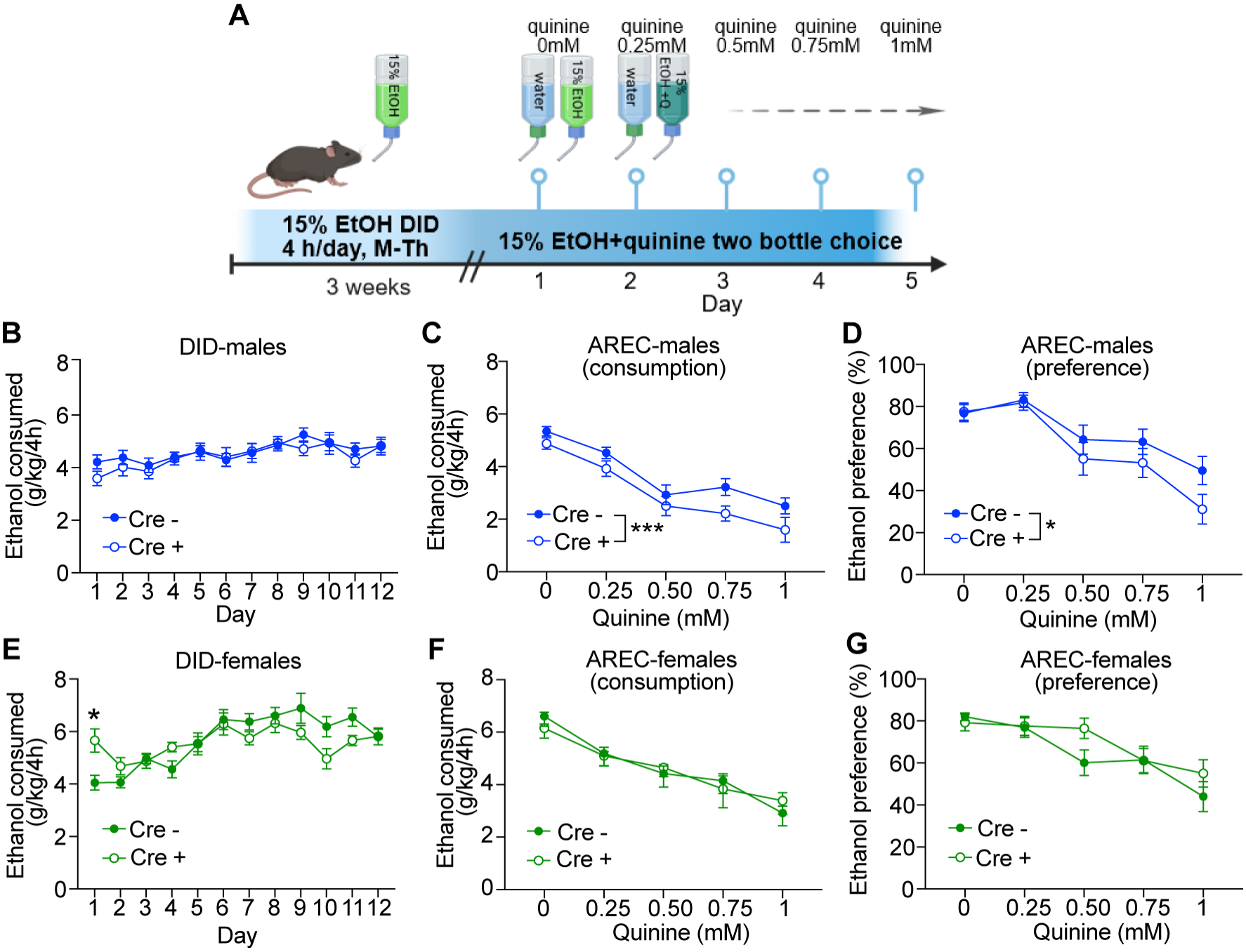
Decreased aversion-resistant ethanol consumption (AREC) in male *Bcan*^PVKO^ mice. (**A**) Experimental design for ethanol consumption tests. *Bcan* floxed (Cre-) and *Pvalb*-IRES-Cre; *Bcan* floxed (Bcan^PVKO^, Cre+) mice underwent 3 weeks of one-bottle drinking in the dark (DID) for binge ethanol consumption followed by 5 days of two-bottle choice in the 4^th^ week with quinine-adulterated ethanol (AREC). (**B**) Male ethanol consumption (g/kg/4h) during DID. (**C**) Male ethanol consumption during AREC, **\*\*\***main genotype effect by two-way ANOVA, F_(1, 129)_ = 11.98, *p*=0.0007. (**D**) Male ethanol preference (%) during AREC, *main genotype effect by two-way ANOVA, F_(1,129)_ = 4.31, *p* = 0.0399. (**E**) Female ethanol consumption during DID. (**E**) Female ethanol consumption during AREC. (**F**) Female ethanol preference (%) during AREC. Males, n=15 Cre- and 13 Cre+; females, n=12 Cre- and 12 Cre+. Data are shown as the mean +/- SEM.

### *Bcan*^aKO^ does not affect ethanol consumption

Astrocytes are the major cellular population that produces BCAN (42). We generated *Bcan*^aKO^ mice and verified deletion by performing a western blot on protein lysates from the cortex. BCAN protein was visibly absent in *Bcan*^aKO^ mice (Figure S2), demonstrating effective knockout. *Bcan*^aKO^ mice were tested for ethanol consumption using the same procedure as in Figure 2. *Bcan*^aKO^ mice did not differ from controls in DID or AREC (Figure 3), indicating that BCAN produced by astrocytes does not contribute to ethanol intake.

**Figure 3.**
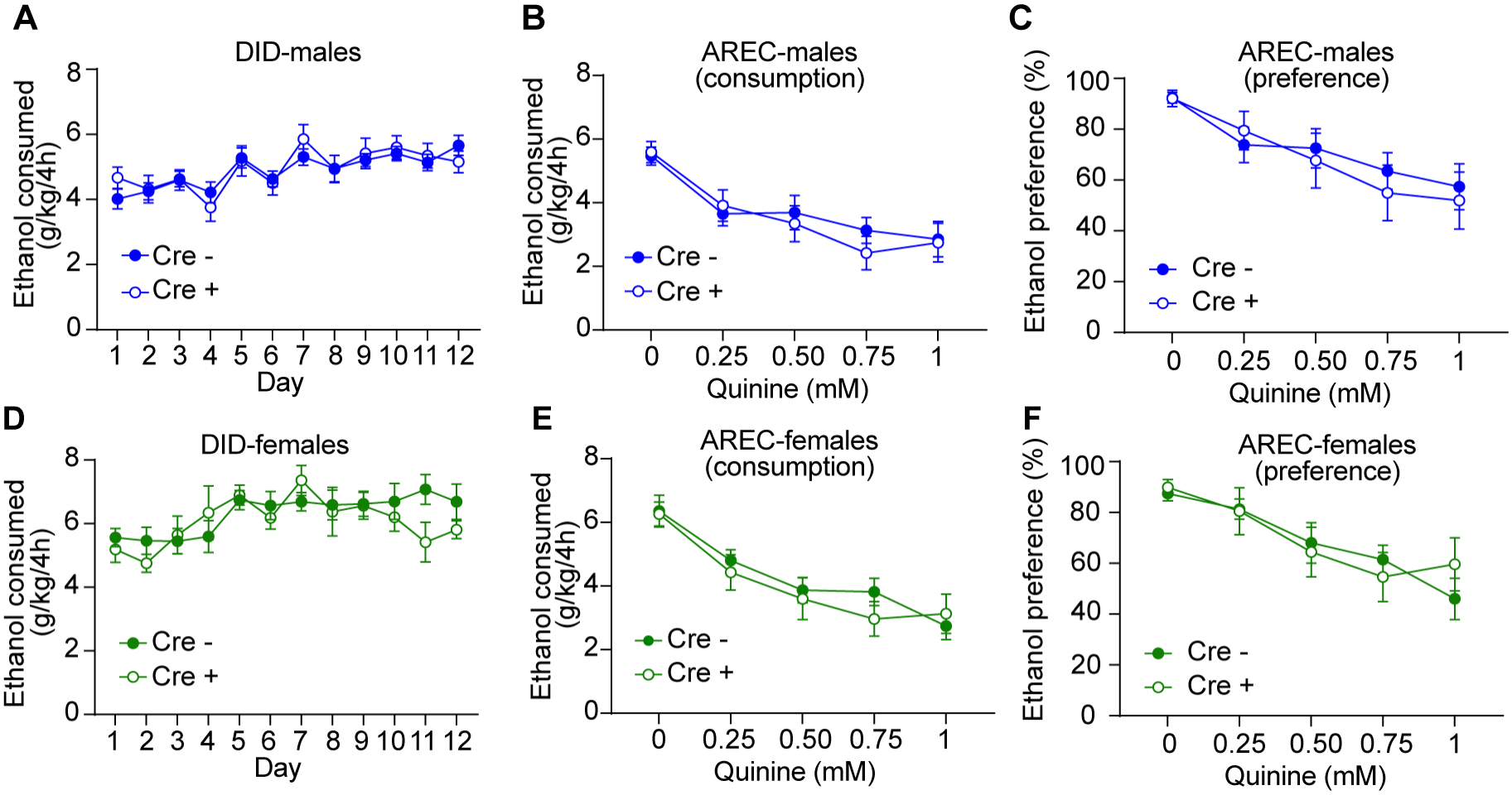
*Bcan* deletion in astrocytes does not affect ethanol consumption. *Bcan* floxed (Cre-) and Aldh1l1-Cre/ERT2; *Bcan* floxed (*Bcan*^aKO^, Cre +) mice underwent three weeks of one-bottle DID, followed by two-bottle choice for quinine-adulterated ethanol (AREC) in the 4^th^ week. (**A**) Male ethanol consumption (g/kg/4h) during DID. (**B**) Male ethanol consumption during AREC. (**C**) Male ethanol preference (%) during AREC. (**D**) Female ethanol consumption during DID. (**E**) Female ethanol consumption during AREC. (**F**) Female ethanol preference during AREC. Males, n= 14 Cre- and 11 Cre+; females, n=13 Cre- and 11 Cre+. Data are displayed as mean +/- SEM.

### Reduced PV immunoreactivity in the AIC of *Bcan*^PVKO^ mice

Constitutive *Bcan*^KO^ or *Bcan* knockdown in PV neurons reduced PV immunoreactivity and attenuated PNNs on PV neurons in the hippocampus and nucleus accumbens, respectively (34, 35). We measured the effect of *Bcan*^PVKO^ on PV immunoreactivity and PNNs on PV neurons in the AIC (Figure 4A), a brain region involved in AREC. The number of PV neurons and PNNs, and the percentage of PV cells enclosed by PNNs, did not differ between *Bcan*^PVKO^ and control mice (Figure 4B-G). However, *Bcan*^PVKO^ mice had reduced PV staining compared with controls (Figure 4H, I, L, M). Similar decreases in PV staining were observed in the hippocampus CA1 of *Bcan*^PVKO^ mice (Figure S3), consistent with a prior study (34), and in the AIC of male *Bcan*^PVKO^ mice that had undergone the DID and AREC procedures (Figure S3). In contrast to the decrease in PV immunoreactivity, PNN staining intensity on PV neurons in the AIC of *Bcan*^PVKO^ mice was slightly increased in males and not changed in females (Figure 4J, K, N, O), likely due to BCAN production by astrocytes or compensatory increases in production of other PNN proteins (43). These results indicate that *Bcan* deletion from PV neurons reduces PV levels.

**Figure 4.**
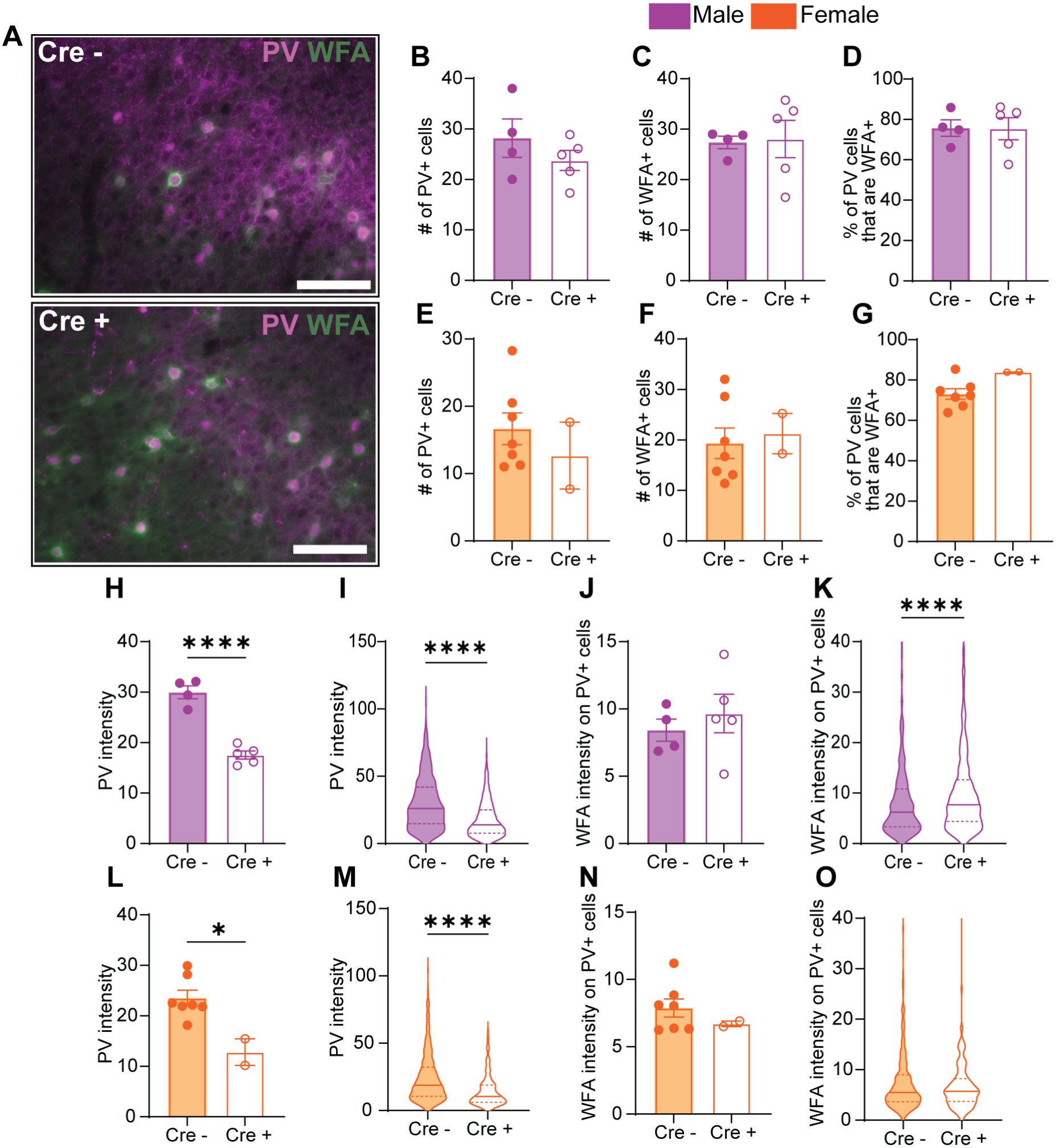
Reduced PV immunoreactivity in the AIC of *Bcan*^PVKO^ mice. (**A**) Representative AIC images showing PV (magenta) and WFA (green) staining in a control (Cre -, top panel) and a *Bcan*^PVKO^ (Cre +, bottom panel) mouse. Scale bar = 100 μm. (**B, E**) Number of PV+ cells/image in (**B**) males and (**E**) females. (**C, F**) Number of WFA+ cells/image in (**C**) males and (**F**) females. (**D, G**) % PV cells that were WFA+ in (**D**) males and (**G**) females. (**H, L**) Average PV intensity per mouse in (**H**) males (unpaired t-test, t = 8.563, df = 7, ****p<0.0001) and (**L**) females (unpaired t-test, t = 3.320, df = 7, *p = 0.0128). (**I, M**) Violin plots of PV intensity per cell in (**I**) males (unpaired t-test, t = 15.76, df = 1757, ****p<0.0001) and (**M**) females (unpaired t-test, t = 7.002, df = 1000, ****p<0.0001). (**J, N**) Average WFA intensity on PV+ cells per mouse in (**J**) males and (**N**) females. (**K, O**) Violin plots of WFA intensity on PV+ cells per cell in (**K**) males (unpaired t-test, t = 4.276, df = 1342, ****p<0.0001) and (**O**) females. Data are shown as mean +/- SEM, except violin plots show median and quartiles; n=4 male Cre-, 5 male Cre+, 7 female Cre- and 2 female Cre+ mice.

### Excitatory inputs onto AIC PV neurons are reduced in *Bcan*^PVKO^ mice

In addition to affecting PV levels, *Bcan*^KO^ or knockdown decreased excitatory inputs onto the soma of PV neurons in several brain regions (34–36). To assess the effect of *Bcan*^PVKO^ on AIC PV neuron synapses, we performed fluorescence immunostaining for VGLUT1, to label presynaptic glutamate inputs, and VGAT, to label presynaptic GABA inputs, onto PV neurons enclosed by PNNs (Figure 5A). *Bcan*^PVKO^ mice had fewer VGLUT1 puncta on PV neurons compared with controls (Figure 5B), whereas VGAT puncta did not differ between *Bcan*^PVKO^ and controls (Figure 5C). These results reveal that *Bcan* regulates excitatory, but not inhibitory, synapses on the soma of AIC PV neurons enclosed by PNNs.

**Figure 5.**
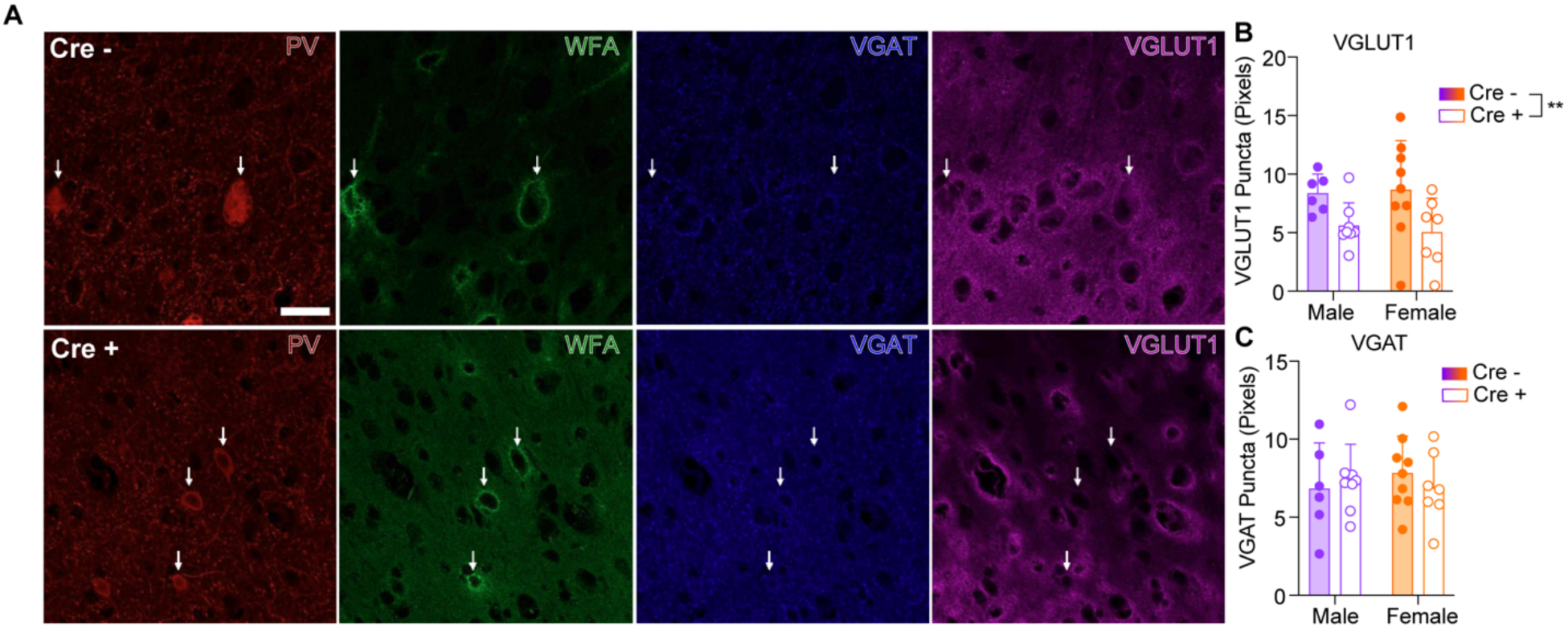
Excitatory inputs onto AIC PV neurons are reduced in *Bcan*^PVKO^ mice. (**A**) Representative fluorescence images of WFA (green) and PV (red), VGAT (blue), and VGLUT1 (magenta) immunostaining in the AIC of control (Cre -, top row) and *Bcan*^PVKO^ (Cre+, bottom row). Scale bar = 25 μm. (**B**) Quantification of VGLUT1 puncta surrounding PV+; WFA+ cells. **main genotype effect by two-way ANOVA, F_(1, 26)_ = 8.386, p = 0.0076. (**C**) Quantification of VGAT puncta surrounding PV+; WFA+ cells. Data are shown as the mean +/- SEM, n=6 male Cre -, 8 male Cre+, 9 female Cre – and 7 female Cre+.

### Sex differences in AIC PV neuron excitability

Given the decrease in PV immunoreactivity and excitatory synaptic inputs onto PV neurons in *Bcan*^PVKO^ mice, we next tested whether intrinsic excitability and excitatory synaptic transmission were altered in AIC PV neurons in ethanol naïve *Bcan*^PVKO^ mice. To label PV neurons, we injected mice with AAV expressing tdTomato from the E2 regulatory element, which displays 80-90% selectivity for PV neurons in the neocortex (44), and we subsequently performed *ex-vivo* whole-cell patch-clamp electrophysiology on AIC PV neurons. In a current-step protocol, the number of evoked action potentials did not significantly differ between *Bcan*^PVKO^ and control mice within each sex (Figure 6B, C). There were also no differences in membrane resistance and rheobase between genotypes (Figure 6D, F). Interestingly, AIC PV neurons in female mice had higher resting membrane potential and increased sag ratio than cells from male mice (Figure 6E, G). There was also a nonsignificant trend towards decreased sag ratio in *Bcan* PVKO mice compared with controls. Despite reduced VGLUT1+ inputs onto PV neurons, sEPSC frequency and amplitude were unaffected by *Bcan*^PVKO^ (Figure 6H, I). Together, these results suggest that AIC PV neurons in female mice are more excitable than in male mice.

**Figure 6.**
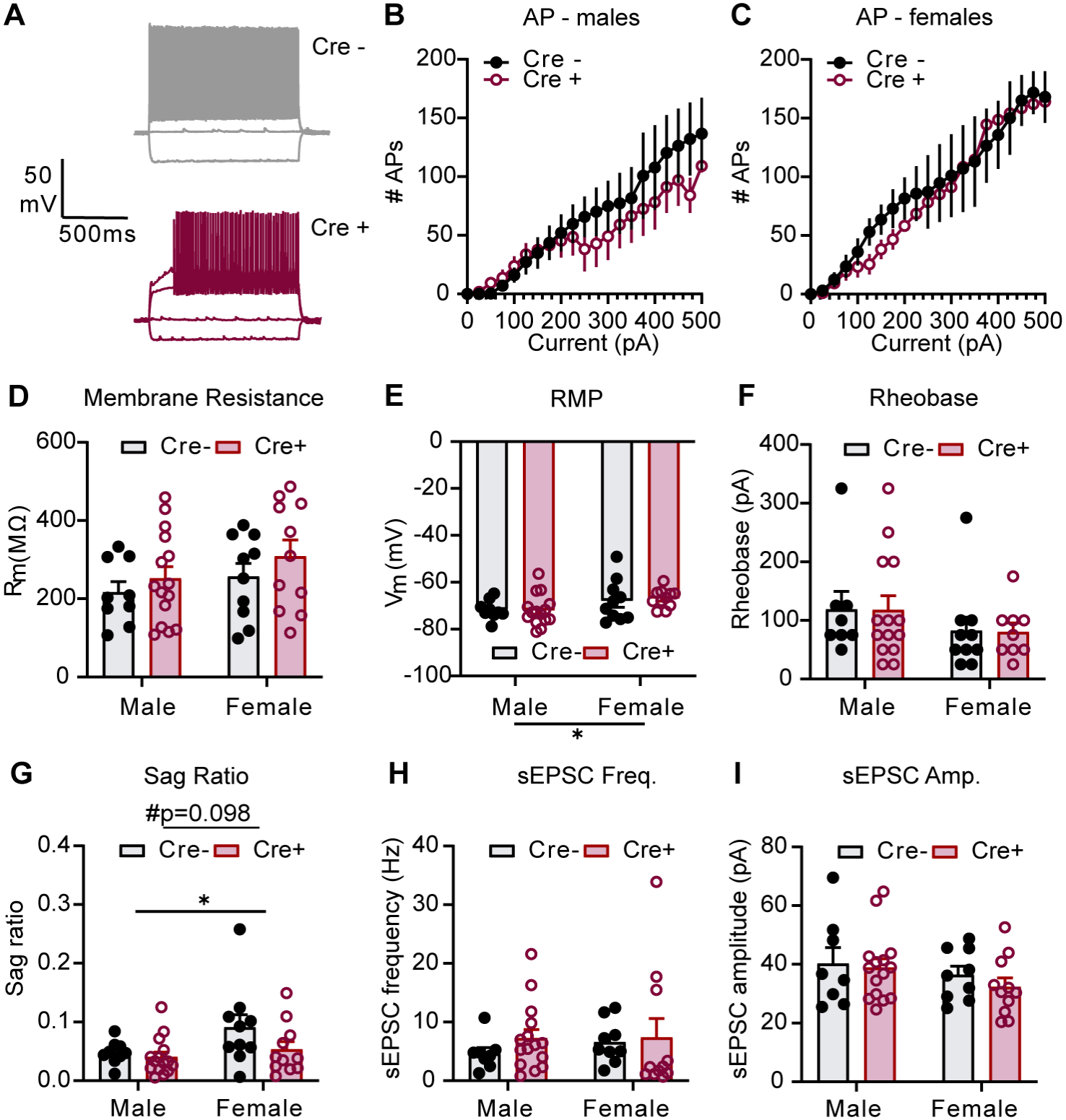
Sex differences in the excitability of AIC PV neurons. Whole-cell patch clamp electrophysiology of AIC PV neurons from control (Cre -) and *Bcan*^PVKO^ (Cre +) mice. (**A**) Voltage-clamp representative traces. (**B-C**) Number of action potentials elicited by a current-step protocol in (**B**) male and (**C**) female mice. (**D**) Membrane Resistance (Rm). (**E**) Resting membrane potential (Vm). *main sex effect by two-way ANOVA, F _(1,41)_ = 5.496, *p* = 0.024. (**F**) Rheobase. (**G**) Sag ratio. *main sex effect by two-way ANOVA, F_(1, 41)_ = 4.412, *p* = 0.0419. # sex by genotype interaction trend, F_(1, 41)_ = 2.870, *p* = 0.0978. (**H**) Spontaneous excitatory post-synaptic current (sEPSC) frequency. (**I**) sEPSC amplitude. Data points represent individual cells from n=3-5 mice/group and are presented as mean +/- SEM.

### *Bcan* depletion in male AIC neurons reduces AREC and PNNs on PV neurons

Enzymatic disruption of the AIC ECM via microinjection of chondroitinase ABC, which degrades chondroitin sulfate proteoglycans, reduced AREC in male mice (31, 32). To determine if *Bcan* expressed by AIC neurons regulates ethanol intake, we injected AAV-hSyn-EGFP-Cre or AAV-hSyn-EGFP control virus bilaterally into the AIC of *Bcan* floxed mice to delete *Bcan* from AIC neurons (Bcan^AICKO^). Mice underwent the DID and AREC protocols as in Figure 2. *Bcan*^AICKO^ mice did not significantly differ from controls in DID (Figure 7A, D); however, male *Bcan*^AICKO^ mice had reduced AREC compared with controls (Figure 7B, C). Female *Bcan*^AICKO^ mice did not differ from controls in AREC (Figure 7E, F). We also tested a separate cohort of male *Bcan*^AICKO^ mice for quinine taste sensitivity (quinine in water). *Bcan*^AICKO^ did not affect bitter taste sensitivity (Figure S4). These results indicate that *Bcan*^AICKO^ reduced AREC in males, comparable to the phenotype observed in male *Bcan*^PVKO^ mice.

**Figure 7.**
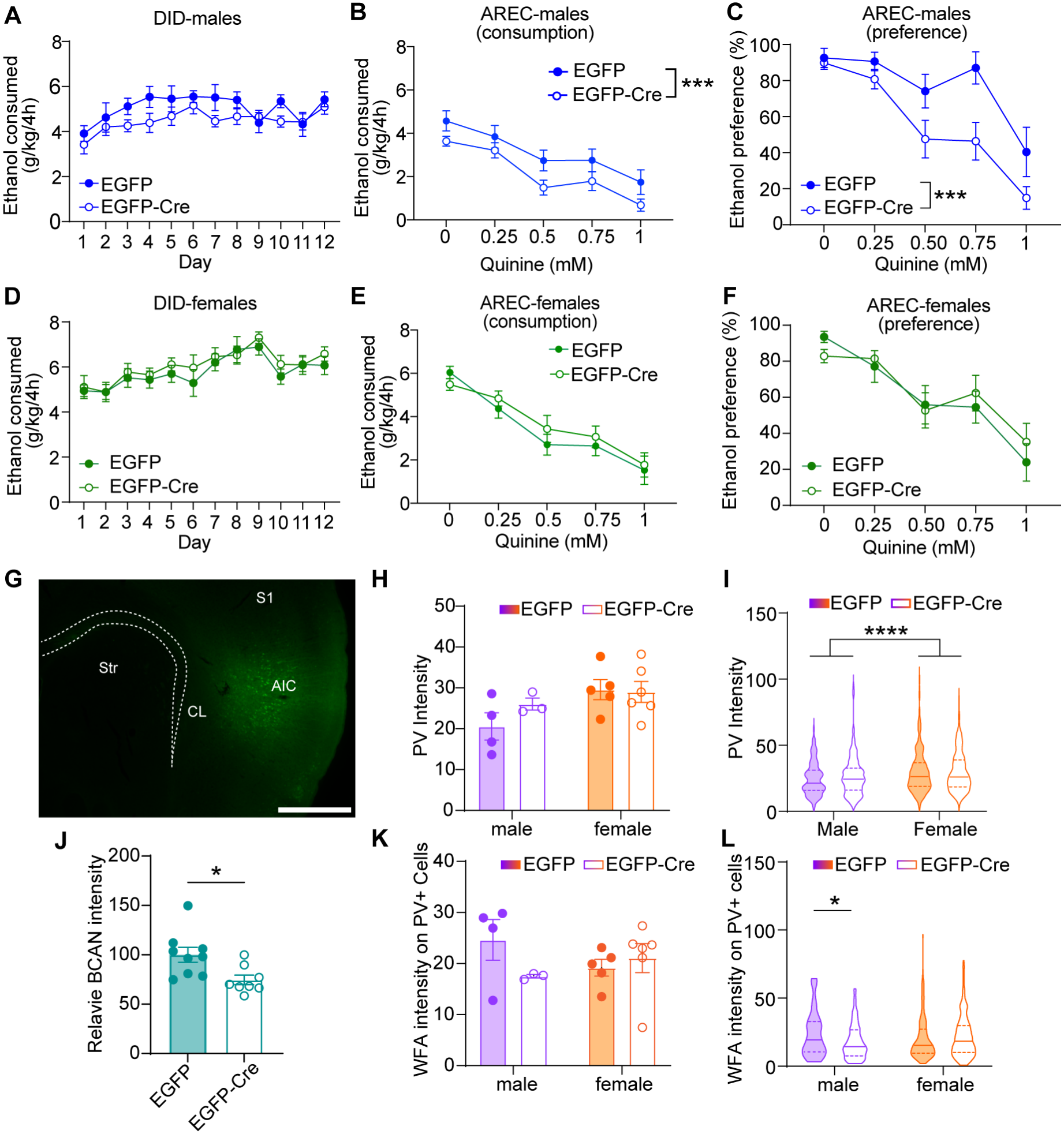
*Bcan* depletion AIC neurons of male mice reduces AREC and PNNs on PV neurons. *Bcan* floxed mice were injected with AAV5-hSyn-EGFP (EGFP, n=8 males and 10 females) or AAV5-hSyn-EGFP-Cre (EGFP-Cre, n=10 males and 12 females) virus into the AIC. Three weeks after injection, they were tested for one-bottle DID for 3 weeks, followed by two-bottle choice for quinine-adulterated ethanol (AREC) for 5 days. After ethanol consumption tests, fluorescence immunostaining was performed to check injection sites and measure PV and WFA (n=4 male EGFP, 3 male EGFP-Cre, 5 female EGFP, and 6 female EGFP-Cre) or BCAN around PV neurons (n= EGFP, n=9 cells from 2 mice; EGFP-Cre, n=8 cells from 2 mice). (**A**) Male ethanol consumption (g/kg/4 h) during DID. (**B**) Male ethanol consumption (g/kg/4 h) during AREC. *main genotype effect by two-way ANOVA, F _(1,80)_ = 13.5, *p* = 0.0004. (**C**) Male ethanol preference (%) during AREC, ***main genotype effect by two-way ANOVA, F _(1,80)_ = 15.84, *p* = 0.0002. (**D**) Female ethanol consumption (g/kg/4 h) during DID. (**E**) Female ethanol consumption (g/kg/4 h) during AREC. (**F**) Female ethanol preference (%) during AREC. (**G**) Representative image of viral transduction in the AIC. Scalebar, 0.6 mm. (**H**) Average PV intensity per mouse. (**I**) Violin plots of PV intensity per cell. ****main sex effect by two-way ANOVA, F _(1, 1188)_ = 16.31, *p*<0.0001. (**J**) BCAN intensity surrounding PV neurons. Each data point is an individual cell. *p<0.05 by t-test. (**K**) Average WFA intensity on PV+ cells per mouse. (**L**) Violin plots of WFA intensity on PV+ cells per cell. *p<0.05, male EGFP vs. male EGFP-Cre and male EGFP-Cre vs. female EGFP-Cre by Sidak’s multiple comparisons test after two-way ANOVA, sex by genotype interaction F _(1, 523)_ = 6.546, *p*=0.0108.

After completing the ethanol consumption tests, we measured BCAN, PV and PNN staining in virally transduced AIC from a subset of mice (Figure 7G). BCAN staining around PV neurons was reduced in *Bcan*^AICKO^ mice compared with controls (Figure 7J). *Bcan*^AICKO^ did not affect PV or PNN+ cell numbers (Figure S5) or PV staining intensity (Figure 7H, I). However, PNN staining on PV neurons was reduced in male *Bcan*^AICKO^ mice compared with controls (Figure 7K, L).

## DISCUSSION

Here we show that male *Bcan*^PVKO^ and *Bcan*^AICKO^ mice consume less ethanol in the AREC test but consume comparable ethanol amounts in the DID test. These results indicate that binge alcohol drinking and inflexible alcohol drinking are molecularly dissociable behaviors and that PV and AIC neurons play an important role in inflexible alcohol drinking. Notably, we also found that *Bcan* KO in astrocytes, which produce the majority of BCAN (45), had no effect on ethanol consumption, as measured by DID or AREC. These results implicate BCAN in AIC PV neurons as a key contributor to inflexible alcohol drinking in males.

Our results demonstrate a sex-specific role for BCAN in AREC, as BCAN depletion had no effect on AREC in female mice. These results are consistent with the finding that degrading the ECM, including PNNs, which preferentially surround PV neurons, in the AIC of male mice reduced AREC but had no effect in female mice (31). Females engage in higher levels of AREC than males (28, 31, 46–48). Previous studies in prelimbic cortex have found that PV neurons from female mice are intrinsically more excitable than those from males (7, 41). Our electrophysiological results in AIC suggest a similar sex difference, in that PV cells from females rest at more depolarized potentials. PV cells from females also displayed greater hyperpolarization sag, a depolarizing cation current mediated by HCN channels. Estrogen signaling through estrogen receptor β (49) represents a likely molecular mechanism contributing to these sex differences. Estrogen also bidirectionally regulates PNNs and PV levels, and PNNs and PV levels fluctuate throughout the estrous cycle (40, 50, 51). The lack of an ethanol consumption phenotype in female *Bcan*^PVKO^ and *Bcan*^AICKO^ mice may be due to estrogen effects on PV neurons compensating for BCAN deletion. Although AREC did not differ between female *Bcan*^PVKO^ and controls, female *Bcan*^PVKO^ mice exhibited increased sensitivity to quinine in water when compared with female controls, indicating that BCAN in female PV neurons is involved in sensory processing of bitter taste.

Given the importance of the AIC in AREC, we investigated the cellular consequences of *Bcan*^PVKO^ in this region. We found that PV immunoreactivity and excitatory presynaptic puncta on PV neurons were reduced in *Bcan*^PVKO^ mice. Low PV expression is associated with reduced excitatory synapses and increased plasticity of PV neurons (52). Previous studies found decreased PV levels and excitatory synaptic inputs on PV neurons in *Bcan*^KO^ mice (34) and upon shRNA-mediated *Bcan* knockdown in PV neurons in the hippocampus and nucleus accumbens (34, 35). Our results in the AIC are consistent with this, demonstrating that BCAN is important for maintaining excitatory drive onto PV neurons. The *Bcan* gene generates two different splice variants, one producing a secreted form of BCAN (BCAN1, ∼145 kDa) and the other producing a GPI-anchored extracellular form (BCAN2, ∼80 kDa) (53). PV neurons are biased toward production of BCAN2 (34, 35), which is involved in excitatory synaptic maturation onto PV neurons (34). In *Bcan* floxed mice, deletion of both transcripts was expected because the floxed exons are common; we speculate that loss of BCAN2 contributed to the decrease in excitatory synapses on AIC PV neurons. In the hippocampus, decreased excitatory synapses on PV neurons in *Bcan*^KO^ mice was associated with decreased sEPSC frequency on PV neurons (34). We predicted a similar reduction in sEPSC frequency on PV neurons in the AIC of *Bcan*^PVKO^ mice. There are several non-exclusive biological and methodological reasons that could contribute to this difference. First, it is possible that BCAN arising from astrocytes has a role in regulating synaptic strength. Second, our experiment was conducted with adult mice (versus postnatal day 30), so it is possible that compensation in adult animals accounted for the lack of an effect of *Bcan*^PVKO^ on excitatory neurotransmission in AIC PV neurons. Finally, not all PV neurons express BCAN, so some S5E2-expressing cells in the control mice may not have expressed BCAN; it is also possible that some S5E2-expressing cells did not express PV or expressed PV below the threshold of Cre-mediated recombination, increasing the chances of a false-negative result.

Although PV staining was reduced in *Bcan*^PVKO^ mice, AIC PNN staining was unaffected. A previous study found that PNNs in the hippocampus of *Bcan*^KO^ mice were more diffuse than in controls, and that the CSPG neurocan was upregulated in *Bcan*^KO^ mice (43). The lack of an effect of *Bcan* depletion in PV neurons on PNN staining is likely due to continued production of BCAN by glia such as astrocytes, or an upregulation of other PNN CSPGs recognized by WFA such as neurocan or aggrecan. Interestingly, we found that in male *Bcan*^AICKO^ mice, PV immunoreactivity was not changed, but PNN intensity on PV neurons was reduced. Differences in the effects of *Bcan* deletion on PV and PNN levels in *Bcan*^PVKO^ vs *Bcan*^AICKO^ may be due to developmental effects of *Bcan*^PVKO^ in contrast to adult-specific Bcan^AICKO^. Nonetheless, our results support an important role for BCAN in AIC PV neurons in males in inflexible alcohol drinking and suggest that the decrease in AREC in male mice with AIC ECM degradation by chondroitinase ABC (31, 32) may be due, in part, to disrupted BCAN function on PV neurons.

BCAN flanks excitatory synapses and is important for synaptic localization of GluA1-containing AMPA receptors and potassium channels (34). Notably, 3-4 weeks of intermittent access to ethanol increased excitatory neurotransmission onto cortical PV neurons in male mice, indicative of increased postsynaptic AMPA receptor function and excitatory synapse number (7). BCAN may contribute to these ethanol-induced adaptations of cortical PV neurons, as we previously found that BCAN protein was increased in the AIC of male mice after chronic binge drinking (20). Although we did not measure excitatory synapse density or excitatory neurotransmission on PV neurons in the *Bcan*^PVKO^ mice after ethanol consumption, we found that PV levels were reduced in both ethanol naïve and ethanol-exposed *Bcan*^PVKO^ mice, indicating sustained dysregulation of PV neurons after binge ethanol drinking in *Bcan*^PVKO^ mice.

Together, our results add important knowledge regarding specific ECM proteins and the contribution of PV neurons to inflexible alcohol drinking. Ablation of PV neurons in the dorsolateral striatum similarly reduced inflexible alcohol consumption (54). Here, we have identified BCAN as an important ECM mediator of inflexible alcohol drinking, a canonical AUD symptom. BCAN was recently shown to be decreased in the serum of individuals with AUD (55), indicating the translational potential of BCAN as a novel therapeutic target for AUD treatment.

## LIMITATIONS

Our results suggest that BCAN in PV neurons in the AIC regulate AREC. We only tested for the effects of *Bcan* knockout in AIC neurons and not AIC PV neurons, although in the cortex, PV neurons are the only neuronal subtype that express *Bcan*. We did not determine the effect of *Bcan*^PVKO^ or *Bcan*^AICKO^ on the activity of PV neurons during AREC or measure excitatory synapse density or neurotransmission following ethanol consumption. Finally, we used one behavioral measure of inflexible ethanol consumption (quinine adulteration of ethanol). Other models of punishment-resistant ethanol consumption should be performed in the future to determine the generalizability of *Bcan*^PVKO^ and *Bcan*^AICKO^ on compulsive alcohol drinking.

## ACKNOWLEDGEMENTS

This work was funded by the National Institutes of Health/National Institute on Alcohol Abuse and Alcoholism, grants F31AA031397 to CBF; R01AA032245 to MEJ; U01AA020889 to GEH; U01AA020912, R01AA027231 and P50AA022537 to AWL. Services in support of the research project were provided by the VCU Massey Comprehensive Cancer Center Transgenic/Knockout Mouse Shared Resource and the VCU Microscopy Core, supported, in part, with funding from NIH-NCI Cancer Center Support Grant P30CA016059.

