## Supplementary Material for "Sex Specific Role for Neuronal Brevican in Aversion Resistant Ethanol Consumption"

*Corresponding author:
Amy.Lasek@vcuhealth.org
1220 East Broad Street
Richmond, VA 23298

### SUPPLEMENTARY METHODS

#### Generation of *Bcan* floxed mice

CRISPR/Cas9 gene editing was used to create a *Bcan* floxed mouse line on an inbred C57BL/6J genetic background by inserting loxP sites into introns 2 and 4. CRISPOR (1) was used to identify gRNA target sites (Table S1 and Fig.1), which were used to create Alt-R CRISPR-Cas9 crRNAs (IDT DNA, Coralville, IA). crRNAs were individually hybridized to Alt-R CRISPR-Cas9 tracrRNA (IDT DNA) to produce gRNAs. Repair templates (Table S1) to insert loxP sites were PAGE-purified 140-nucleotide Ultramer single-stranded DNA oligonucleotides (IDT DNA) with three phosphorothioate modifications on each end (2). Alt-R HiFi Cas9 Nuclease V3 protein was purchased from IDT DNA. CRISPR gene editing followed procedures described previously (3), except that a CUY21 Edit II Pulse Generator (BEX CO, Inc., Tokyo, Japan) was used for electroporation.

Five male founder animals were produced that harbored a correctly inserted 3’ loxP site following editing in C57BL/6J (JAX Strain #: 000664) embryos using 3’a (n=2) or 3’b (n=3) gRNAs and 3’ repair oligonucleotide. These founders were mated to C57BL/6J females and pooled embryos were edited using a 5’ gRNA and 5’ repair oligonucleotide. Four second-generation founders correctly harboring both loxP sites were mated to C57BL/6J mice. One of these founders (#5784) transmitted both loxP sites to offspring, demonstrating that both sites were in cis, and these offspring were used to establish the *Bcan* floxed mouse line. This founder was screened using PCR/Sanger sequencing for the top 7-10 off-target sites predicted by CRISPOR (1) for each of the three gRNAs used, all of which were unmodified. All founder mice and their first-generation offspring were genotyped by PCR amplification of the loxP insertion sites (Figure 1 and Table S1) followed by Sanger sequencing.

#### Sucrose consumption tests

For sucrose drinking in the dark (DID), mice were given a bottle containing 2% sucrose in tap water for a period of four hours for four consecutive days per week, three hours into the dark cycle (lights off at 10 am and on at 10 pm). Consumption (ml) was recorded following each session and sucrose consumed (g sucrose/kg mouse body weight) was calculated. For the next three consecutive days, mice were not given sucrose solution and had access to their standard water bottle. This occurred for three cycles totaling three weeks.

The week following sucrose DID, mice were exposed to a five-day drinking protocol as follows: Each day, mice were given two bottles three hours into their dark cycle, one containing water and one containing a solution of 2% sucrose (or tap water) and quinine and allowed to drink for four hours. Each successive day, the concentration of quinine accompanying the sucrose (or tap water) solution was increased (0, 0.25, 0.5, 0.75 and 1 mM). The bottle placement was alternated each day to account for any side preference. Following each drinking session, sucrose (or water) consumption (g sucrose/kg mouse body weight; ml water/kg mouse body weight) and sucrose (or water) preference was recorded.

#### Stereotaxic surgery and viral injections

Mice (30-35 weeks of age) were anesthetized with ketamine and xylazine (100 mg/kg and 8 mg/kg, respectively, for bilateral AAV-hSyn-EGFP-Cre and AAV-hSyn-EGFP injections) or isoflurane (5% induction, 1.5-2.0% maintenance in 100% O2, for unilateral AAV-S5E2-tdTOM-nlsdTOM injections) and mounted on a stereotaxic frame. Prior to surgery, mice received a subcutaneous injection of meloxicam or carprofen (5 mg/kg) dissolved in 0.9% saline. The scalp was shaved and disinfected with betadine, and a midline incision was made to expose the skull. A small burr hole was drilled above the injection site in the insular cortex (AP: +1.5 mm, ML: ±3.0 mm [±2.9 mm for mice weighing <25 g], DV: -2.6 mm). For fluorescently labeling AIC PV interneurons, 0.4 μL of AAV-S5E2-tdTOM-nlsdTOM (Addgene #135630) was unilaterally injected into the AIC (AP: +1.5 mm, ML: ±3.0 mm [±2.9 mm for mice weighing <25 g], DV: -2.6 mm.) at a rate of 0.1 μL/min. Specific information of viruses used and their providers were as follows: pAAV-S5E2-dTom-nlsdTom was a gift from Jordane Dimidschstein (Addgene viral prep # 135630-AAV9; http://n2t.net/addgene:135630; RRID:Addgene_135630), pENN.AAV.hSyn.HI.EGFP-Cre.WPRE.SV40 was a gift from James M. Wilson (Addgene viral prep # 105540; http://n2t.net/addgene:105540; RRID:Addgene_105540); pAAV5-hSyn-eGFP was a gift from Bryan Roth (Addgene viral prep # 50465; http://n2t.net/addgene:50465; RRID:Addgene_50465). Following virus injection, the syringe remained in place for 2 min following infusion before being slowly withdrawn. The incision was closed with veterinary adhesive (Vetbond) and sutures, and mice recovered on a heating pad in a clean cage before being returned to their home cage. Mice were monitored and received postoperative injections carprofen or meloxicam (5 mg/kg, i.p.; 5mg/kg, s.c.) once daily for 72 h.

#### Brain slice preparation

Mice were decapitated under isoflurane anesthesia; brains were immediately dissected and placed in *N*-methyl-D-glucamine (NMDG) cutting solution, (in mM: 93 NMDG, 20 HEPES, 2.5 KCl, 0.5 $CaCl_2$, 10 $MgCl_2$, 1.2 $NaH_2PO_4$, 25 glucose, 5 Na-ascorbate, and 3 Na-pyruvate). Coronal slices (300-μM) of the insula (AP= +1.5 mm, ML = ± 3.0 mm (2.9 mm < 25g), DV = -2.6mm) were prepared in room-temperature NMDG solution. Slices recovered for 10 minutes in warm (32-35°C) NMDG solution and were then transferred to room temperature artificial cerebral spinal fluid (ACSF) (in mM:119 NaCl, 2.5 KCl, 2 $CaCl_2$, 1 $MgCl_2$, 1 $NaH_2PO_4$, 11 glucose, and 26 $NaHCO_3$) for at least 1 hour before recordings. All solutions were oxygenated (95% $O_2$ / 5% $CO_2$).

#### Ex vivo whole-cell patch-clamp electrophysiology

Data were acquired using a Multiclamp 700B amplifier and pCLAMP 11 software (Molecular Devices). Slices were transferred to the recording chamber and perfused at 2mL/min with heated ACSF (30-32°C). For all whole-cell patch-clamp recordings, cells were patched with a borosilicate glass pipette pulled to 3-5 MΩ with a horizontal electrode puller (P-1000, Stutter Instruments). Pipettes were filled with a potassium-based internal solution (in mM: 125 K-gluconate, 4 NaCl, 10 HEPES, 0.1 EGTA, 4 MgATP, 0.3 $Na_2GTP$, 10 Tris-phosphocreatine). Putative PV cells in the insula were identified by tdTomato fluorescence and confirmed via characteristic fast-spiking phenotype. After gaining whole-cell access, PV-INs were dialyzed for 5 minutes under voltage-clamp at -80mV. Membrane properties were then assessed under current-clamp as described. A series of current injections (1s, starting at -150pA, ending at +500pA, increments of 25pA) were applied to patched cells. Resting membrane potential ($V_m$) was determined as the average baseline membrane potential prior to current injections. Membrane resistance ($R_m$) was calculated as the slope of the hyperpolarizing membrane potential over three injections [-75, -50, -25pA] (34,35). Rheobase was determined as the minimal current injection needed to elicit firing. Cells were then returned to voltage-clamp configuration. Spontaneous excitatory postsynaptic currents (sEPSCs) were electrically isolated at -80mV, near the reversal potential for chloride (34). AMPAR-mediated sEPSCs on fast-spiking cells were identified using pattern-matching event detection software (ClampFit). The template was generated from PFC PV-IN recordings (match threshold 3.5) and did not detect events in NBQX (4). Data for electrophysiology studies was processed using ClampFit (Molecular Devices).

#### Light/Dark Box and Open-Field Locomotor Activity Tests

Following a 1-hour acclimation to the behavioral room in their home cages, mice were placed in individual open field chambers (26.7 × 26.7 × 20.3 cm Plexiglas boxes). Chambers were connected to a computerized three-dimensional activity monitoring system (Fusion v5.3; Omnitech Electronics Inc.) that recorded infrared photobeam breaks. Locomotor activity was measured for 30 minutes. Mice were tested two days later in the light-dark box. The open-field Plexiglas boxes were divided into equally sized light or dark compartments (25 × 12 × 20 cm each) using a black plastic partition with an opening in the middle for light–dark transitions. Preference for the light or dark side was assessed by measuring the time mice spent in each chamber in a 5-minute test session.

#### Western blot

Frozen tissue was lysed and homogenized using a TissueLyser in ice cold 1X RIPA buffer (Cell Signaling Technology) with 1X Halt protease and phosphatase inhibitors (ThermoFisher Scientific). Protein concentrations were determined using the Pierce BCA Protein Assay kit (ThermoFisher Scientific). Equal amounts of protein (15 μg) in SDS loading buffer with 2-mercaptoethanol were separated by gel electrophoresis on precast 4%–12% NOVEX™ Tris-Glycine Mini Protein gels and transferred to nitrocellulose membranes using the Miniblot Module

(ThermoFisher Scientific). Membranes were blocked with 5% BSA in TBST. Membranes were incubated with primary (4°C, overnight) and secondary (1 h, room temperature) antibodies in 5% BSA in TBST (20 mM Tris, 150 mM NaCl, pH 7.4, 0.1% Tween-20). Primary antibodies were the following: Mouse anti-brevican (#610894, BD Bioscience), rabbit anti-β-actin (#8457-S, Cell Signaling). Secondary antibodies were the following: donkey anti-mouse IgG (H+L) DyLight™ 680 (#SA510170, Invitrogen) and IRDye® 800CW goat anti-rabbit IgG (#92632211, LI-COR). Blots were imaged on an Azure 500 Near-Infrared Fluorescent Imager (Azure Biosystems, Dublin, CA USA). Band intensities were analyzed using ImageJ (National Institutes of Health).

**Table S1.** Genotyping primers, gRNA target sites, and gene editing repair templates for generating *Bcan* floxed mouse.

| Name | Sequence (5' → 3') |
| --- | --- |
| *Bcan* 5' gRNA target site | TTGGGAACCCTAGTAAGTAG |
| *Bcan* 5' repair oligonucleotide | A*A*G*GGCTGGAGCCAACTGCAAAATAGGGATGAA<br>TTGGGAACCCTAGTAAGAAGCTTATAACTTCGTATA<br>ATGTATGCTATACGAAGTTATTAGGGGAGTCTTGGG<br>GGTCAGAGTTGCAAAGGAGCACGAGGCAGGAG*G*<br>C*T |
| *Bcan* 5'F genotyping primer | GGACCATGTCTCTGCTGCAT |
| *Bcan* 5'R genotyping primer | GCCCAGGGTCCTGAATTTGA |
| *Bcan* 3'a gRNA target site | CAGACCAATTTTCTTTCCAG |
| *Bcan* 3'b gRNA target site | TCCTCAGGATTCCCTGCCTC |
| *Bcan* 3' repair oligonucleotide | A*T*G*CTTGCTACCTCCTCCCTCCATCGAAGTTCCTC<br>AGGATTCCCTGCCTCGAATTCATAACTTCGTATAAT<br>GTATGCTATACGAAGTTATTGGAAAGAAAATTGGTC<br>TGCAGCTCTGCCTGGGCCTTACTTTCCTGC*A*T*C |
| *Bcan* 3'F genotyping primer | CAGAAGAGAGGGGGAGGTCA |
| *Bcan* 3'R genotyping primer | TGCAGGAAAGTAAGGCCCAG |

*Asterisks in vector sequence represent phosphorothioate modifications.

**Table S2.** Statistical test results.

| Figure | Measure | Statistical Test | Result | Multiple comparisons test | Results |
|---|---|---|---|---|---|
| **1C** | *Pvalb*+ cells in $Bcan^{PVKO}$ (BaseScope) | Two-way ANOVA (Genotype x Sex) | Genotype: $F(1,8) = 1.599$, $p = 0.2416$<br>Sex: $F(1,8) = 0.564$, $p = 0.4742$<br>Interaction: $F(1,8) = 4.409$, $p = 0.069$ | Not performed | N/A |
| **1D** | % *Pvalb*+ and *Bcan*+ cells in $Bcan^{PVKO}$ (BaseScope) | Two-way ANOVA (Genotype x Sex) | **Genotype: $F(1,8) = 45.81$, $p = 0.0001$ *****<br>Sex: $F(1,8) = 1.338$, $p = 0.2807$<br>Interaction: $F(1,8) = 0.092$, $p = 0.769$ | Not performed | N/A |
| **1E** | # *Bcan*+ and *Pvalb*- cells in $Bcan^{PVKO}$ (Basescope) | Two-way ANOVA (Genotype x Sex) | Genotype: $F(1,8) = 0.059$, $p = 0.8149$<br>Sex: $F(1,8) = 1.004$, $p = 0.3456$<br>Interaction: $F(1,8) = 1.414$, $p = 0.2685$ | Not performed | N/A |
| **1G** | BCAN staining intensity in $Bcan^{PVKO}$ | Two-way ANOVA (Genotype x Sex) | **Genotype: $F(1,8) = 11.54$, $p < 0.0008$** ***<br>Sex: $F(1,8) = 3.81$, $p = 0.0523$<br>Interaction: $F(1,8) = 0.429$, $p = 0.5123$ | Not performed | N/A |
| **2B** | $Bcan^{PVKO}$ Male DID | Two-way RM ANOVA (Genotype x Time) | Genotype: $F(1,26) = 0.4219$, $p = 0.5217$<br>**Time: $F(11,286) = 4.928$, $p < 0.0001$** ****<br>Interaction: $F(11,286) = 0.6628$, $p = 0.7733$ | Not performed | N/A |
| **2C** | $Bcan^{PVKO}$ Male AREC (consumption) | Two-way ANOVA (Genotype x Concentration) | **Genotype: $F (1, 129) = 11.98$, $p = 0.0007$**<br>**Concentration: $F (4, 129) = 32.90$, $p < 0.0001$** ****<br>Interaction: $F (4, 129) = 0.3558$, $p = 0.8396$ | Not performed | N/A |

| | | | | | |
|---|---|---|---|---|---|
| **2D** | $Bcan^{PVKO}$ Male AREC (preference) | Two-way ANOVA (Genotype x Concentration) | **Genotype: $F(1,129) = 4.31$, $p = 0.0399$ ***<br>**Concentration: $F(4,129) = 16.70$, $p < 0.0001$ ******<br>Interaction: $F(4,129) = 0.866$, $p = 0.4863$ | Not performed | N/A |
| **2E** | $Bcan^{PVKO}$ Female DID | Two-way RM ANOVA (Genotype x Time) | Genotype: $F (1, 22) = 0.2017$, $p=0.6577$<br>**Time: $F (11, 242) = 10.08$, $p<0.0001$******<br>**Interaction: $F (11, 242) = 3.361$, $p=0.0002$** | Šídák's multiple comparisons test | Day 1, Cre- vs Cre+, ****$p=0.0089$** |
| **2F** | $Bcan^{PVKO}$ Female AREC (consumption) | Two-way ANOVA (Genotype x Concentration) | Genotype: $F (1, 110) = 0.01664$, $p = 0.8976$<br>**Concentration: $F (4, 110) = 21.41$, $p < 0.0001$******<br>Interaction: $F (4, 110) = 0.5264$, $p = 0.7165$ | Not performed | N/A |
| **2G** | $Bcan^{PVKO}$ Female AREC (preference) | Two-way ANOVA (Genotype x Concentration) | Genotype: $F (1, 110) = 2.162$, $p=0.1443$<br>**Concentration: $F (4, 110) = 10.84$, $p<0.0001$ ******<br>Interaction: $F (4, 110) = 1.180$, $p=0.3236$ | Not performed | N/A |
| **3A** | $Bcan^{aKO}$ Male DID | Two-way RM ANOVA (Genotype x Time) | Genotype: $F(1,23) = 0.034$, $p = 0.8554$<br>**Time: $F(6.548,150.6) = 8.803$, $p < 0.0001$ ******<br>Interaction: $F(6.548,150.6) = 0.8916$, $p = 0.5096$ | Not performed | N/A |
| **3B** | $Bcan^{aKO}$ Male AREC (consumption) | Two-way ANOVA (Genotype x Concentration) | Genotype: $F(1,115) = 0.2693$, $p = 0.6048$<br>**Concentration: $F(4,115) = 11.07$, $p < 0.0001$ ******<br>Interaction: $F(4,115) = 0.3296$, $p = 0.8576$ | Not performed | N/A |

| | | | | | |
|---|---|---|---|---|---|
| **3C** | $Bcan^{aKO}$ Male AREC (preference) | Two-way ANOVA (Genotype x Concentration) | Genotype: $F(1,115) = 0.2865$, $p = 0.5935$<br>**Concentration: $F(4,115) = 6.862$, $p < 0.0001$ ******<br>Interaction: $F(4,115) = 0.2347$, $p = 0.9183$ | Not performed | N/A |
| **3D** | $Bcan^{aKO}$ Female DID | Two-way RM ANOVA (Genotype x Time) | Genotype: $F(1,22) = 0.5811$, $p = 0.454$<br>**Time: $F(11,242) = 3.728$, $p < 0.0001$ ******<br>Interaction: $F(11,242) = 1.225$, $p = 0.271$ | Not performed | N/A |
| **3E** | $Bcan^{aKO}$ Female AREC (consumption) | Two-way ANOVA (Genotype x Time) | Genotype: $F(1,110) = 0.6109$, $p = 0.4361$<br>**Concentration: $F(4,110) = 15.01$, $p < 0.0001$ ******<br>Interaction: $F(4,110) = 0.4241$, $p = 0.7909$ | Not performed | N/A |
| **3F** | $Bcan^{aKO}$ Female AREC (preference) | Two-way ANOVA (Genotype x Concentration) | Genotype: $F(1,110) = 0.042$, $p = 0.8373$<br>**Concentration: $F(4,110) = 8.371$, $p < 0.0001$ ******<br>Interaction: $F(4,110) = 0.5577$, $p = 0.6938$ | Not performed | N/A |
| **4B** | $Bcan^{PVKO}$ Male AIC, #PV cells | Unpaired t-test | $t = 1.097$, $df = 7$, $p = 0.3089$ | N/A | N/A |
| **4C** | $Bcan^{PVKO}$ Male AIC, #WFA cells | Unpaired t-test | $t = 0.1509$, $df = 7$, $p = 0.8843$ | N/A | N/A |
| **4D** | $Bcan^{PVKO}$ Male AIC, %PV cells WFA+ | Unpaired t-test | $t = 0.040$, $df = 7$, $p = 0.9693$ | N/A | N/A |
| **4E** | $Bcan^{PVKO}$ Female AIC, # PV cells | Unpaired t-test | $t = 0.7839$, $df = 7$, $p = 0.4588$ | N/A | N/A |
| **4F** | $Bcan^{PVKO}$ Female AIC, #WFA cells | Unpaired t-test | $t = 0.3103$, $df = 7$, $p = 0.7654$ | N/A | N/A |

| | | | | | |
|---|---|---|---|---|---|
| **4G** | $Bcan^{PVKO}$ Female<br>AIC, % PV cells WFA+ | Unpaired t-test | $t = 2.111$, $df = 7$, $p = 0.0727$ | N/A | N/A |
| **4H** | $Bcan^{PVKO}$ Male<br>AIC, PV intensity (per mouse) | Unpaired t-test | **$t = 8.563$, $df = 7$, $p<0.0001$****** | N/A | N/A |
| **4I** | $Bcan^{PVKO}$ Male<br>AIC, PV intensity (per cell) | Unpaired t-test | **$t = 15.76$, $df = 1757$, $p<0.0001$****** | N/A | N/A |
| **4J** | $Bcan^{PVKO}$ Male<br>AIC, WFA intensity on PV neurons (per mouse) | Unpaired t-test | $t = 0.6965$, $df = 7$, $p = 0.5086$ | N/A | N/A |
| **4K** | $Bcan^{PVKO}$ Male<br>AIC, WFA intensity on PV neurons (per cell) | Unpaired t-test | **$t = 4.276$, $df = 1342$, $p<0.0001$****** | N/A | N/A |
| **4L** | $Bcan^{PVKO}$ Female<br>AIC, PV intensity (per mouse) | Unpaired t-test | **$t = 3.320$, $df = 7$, $p = 0.0128$*** | N/A | N/A |
| **4M** | $Bcan^{PVKO}$ Female<br>AIC, PV intensity (per cell) | Unpaired t-test | **$t = 7.002$, $df = 1000$, $p<0.0001$****** | N/A | N/A |
| **4N** | $Bcan^{PVKO}$ Female<br>AIC, WFA intensity on PV neurons (per mouse) | Unpaired t-test | $t = 0.8730$, $df = 7$, $p = 0.4116$ | N/A | N/A |

| | | | | | |
|---|---|---|---|---|---|
| **4O** | $Bcan^{PVKO}$ Female<br>AIC, WFA intensity on PV neurons (per cell) | Unpaired t-test | $t = 1.693$, $df = 757$, $p = 0.0909$ | N/A | N/A |
| **5B** | $Bcan^{PVKO}$<br>AIC, VGLUT1 puncta on PV+, WFA+ cells | Two-way ANOVA (Genotype x Sex) | **Genotype: $F (1, 26) = 8.386$, $p=0.0076$****<br>Sex: $F (1, 26) = 0.01506$, $p=0.9033$<br>Interaction: $F (1, 26) = 0.1447$, $p=0.7068$ | Not performed | N/A |
| **5C** | $Bcan^{PVKO}$<br>AIC, VGAT puncta on PV+, WFA+ cells | Two-way ANOVA (Genotype x Sex) | Genotype: $F (1, 26) = 0.04325$, $p=0.8369$<br>Sex: $F (1, 26) = 0.06968$, $p=0.7939$<br>Interaction: $F (1, 26) = 0.6966$, $p=0.4115$ | Not performed | N/A |
| **6B** | $Bcan^{PVKO}$ Male AIC PV # of Action Potentials | Two-way RM ANOVA (Genotype x Current) | Genotype: $F(1,18) = 0.5566$, $p = 0.7181$<br>**Current: $F(1.32,16.96) = 33.94$, $p < 0.0001$ $****$**<br>Interaction: $F(1.32,16.96) = 0.5566$, $p = 0.5129$ | Not performed | N/A |
| **6C** | $Bcan^{PVKO}$ Female AIC PV # of Action Potentials | Two-way RM ANOVA (Genotype x Current) | Genotype: $F(1,14) = 0.6821$, $p = 0.4227$<br>**Current: $F(0.9153,7.322) = 52.34$, $p < 0.0002$ $***$**<br>Interaction: $F(20,160) = 0.5832$, $p = 0.9201$ | Not performed | N/A |
| **6D** | $Bcan^{PVKO}$ Male AIC PV Membrane Resistance | Two-way ANOVA (Genotype x Sex) | Genotype: $F(1,41) = 1.615$, $p = 0.211$<br>Sex: $F(1,41) = 1.933$, $p = 0.172$<br>Interaction: $F(1,41) = 0.056$, $p = 0.814$ | Not performed | N/A |

| | | | | | |
|---|---|---|---|---|---|
| **6E** | $Bcan^{PVKO}$ Male AIC PV Resting Membrane Potential | Two-way ANOVA (Genotype x Sex) | Genotype: $F(1,41) = 0.048$, $p = 0.8277$<br>**Sex: $F(1,41) = 5.496$, $p = 0.024$ ***<br>Interaction: $F(1,41) = 0.1023$, $p = 0.7507$ | Not performed | N/A |
| **6F** | $Bcan^{PVKO}$ Male AIC PV Rheobase (ePhys) | Two-way ANOVA (Genotype x Sex) | Genotype: $F(1,37) = 0.003$, $p = 0.9547$<br>Sex: $F(1,37) = 2.195$, $p = 0.1469$<br>Interaction: $F(1,37) = 0.0004$, $p = 0.9832$ | Not performed | N/A |
| **6G** | $Bcan^{PVKO}$ Male AIC PV Sag Ratio | Two-way ANOVA (Genotype x Sex) | Genotype: $F(1,41) = 2.87$, $p = 0.0978$<br>**Sex: $F(1,41) = 4.412$, $p = 0.0419$ ***<br>Interaction: $F(1,41) = 1.287$, $p = 0.2632$ | Not performed | N/A |
| **6H** | $Bcan^{PVKO}$ Male AIC PV sEPSC Frequency | Two-way ANOVA (Genotype x Sex) | Genotype: $F(1,39) = 0.6457$, $p = 0.4265$<br>Sex: $F(1,39) = 0.2396$, $p = 0.6272$<br>Interaction: $F(1,39) = 0.1836$, $p = 0.6706$ | Not performed | N/A |
| **6I** | $Bcan^{PVKO}$ Male AIC PV sEPSC Amplitude | Two-way ANOVA (Genotype x Sex) | Genotype: $F(1,39) = 0.600$, $p = 0.4433$<br>Sex: $F(1,39) = 2.092$, $p = 0.156$<br>Interaction: $F(1,39) = 0.1353$, $p = 0.715$ | Not performed | N/A |
| **7A** | $Bcan^{AICKO}$ Males<br>DID | Two-way RM ANOVA (Virus x Time) | Virus: $F(1,16) = 2.216$, $p = 0.156$<br>**Time: $F(11,176) = 4.839$, $p < 0.0001$ ****<br>Interaction: $F(11,176) = 1.052$, $p = 0.4032$ | Not performed | N/A |

| | | | | | |
|---|---|---|---|---|---|
| **7B** | $Bcan^{AICKO}$ Males<br>AREC (consumption) | Two-way ANOVA (Virus x Concentration) | **Virus: $F(1,80) = 13.5$, $p = 0.0004$ *****<br>**Concentration: $F(4,80) = 15.48$, $p < 0.0001$ ******<br>Interaction: $F(4,80) = 0.1486$, $p = 0.9631$ | Not performed | N/A |
| **7C** | $Bcan^{AICKO}$<br>Males<br>AREC (preference) | Two-way ANOVA (Virus x Concentration) | **Virus: $F(1,80) = 15.84$, $p = 0.0002$ *****<br>**Concentration: $F(4,80) = 18.02$, $p < 0.0001$ ******<br>Interaction: $F(4,80) = 1.610$, $p = 0.1799$ | Not performed | N/A |
| **7D** | $Bcan^{AICKO}$ Females<br>DID | Two-way RM ANOVA (Virus x Time) | Virus: $F(1,20) = 0.6872$, $p = 0.4169$<br>**Time: $F(11,220) = 6.742$, $p < 0.0001$ ******<br>Interaction: $F(11,220) = 0.2985$, $p = 0.9857$ | Not performed | N/A |
| **7E** | $Bcan^{AICKO}$ Females<br>AREC (consumption) | Two-way ANOVA (Virus x Concentration) | Virus: $F(1,100) = 0.7465$, $p = 0.3896$<br>**Concentration: $F(4,100) = 22.32$, $p < 0.0001$ ******<br>Interaction: $F(4,100) = 0.5183$, $p = 0.7224$ | Not performed | N/A |
| **7F** | $Bcan^{AICKO}$ Females<br>AREC (preference) | Two-way ANOVA (Virus x Concentration) | Virus: $F(1,100) = 0.1274$, $p = 0.7219$<br>**Concentration: $F(4,100) = 14.57$, $p < 0.0001$ ******<br>Interaction: $F(4,100) = 0.5374$, $p = 0.7085$ | Not performed | N/A |
| **7H** | $Bcan^{AICKO}$ PV intensity (per mouse) | Two-way ANOVA (Virus x Sex) | Virus: $F (1, 14) = 0.7717$, $p=0.3945$<br>Sex: $F (1, 14) = 4.541$, $p=0.0513$<br>Interaction: $F (1, 14) = 1.155$, $p=0.3007$ | Not performed | N/A |

| | | | | | |
|---|---|---|---|---|---|
| **7I** | $Bcan^{AICKO}$ PV intensity (per cell) | Two-way ANOVA (Virus x Sex) | Virus: $F (1, 1188) = 0.9267$, $p=0.3359$<br>**Sex: $F (1, 1188) = 16.31$, $p<0.0001$******<br>Interaction: $F (1, 1188) = 1.208$, $p=0.2719$ | Not performed | N/A |
| **7J** | $Bcan^{AICKO}$ BCAN intensity (per cell) | Unpaired t-test | **$t=2.814$, $df=13.31$, $p = 0.0143$*** | Not performed | N/A |
| **7K** | $Bcan^{AICKO}$ WFA intensity on PV+ cells (per mouse) | Two-way ANOVA (Virus x Sex) | Virus: $F (1, 14) = 0.8182$, $p=0.3810$<br>Sex: $F (1, 14) = 0.1088$, $p=0.7464$<br>Interaction: $F (1, 14) = 0.8182$, $p=0.3810$ | Not performed | N/A |
| **7L** | $Bcan^{AICKO}$ WFA intensity on PV+ cells (per cell) | Two-way ANOVA (Virus x Sex) | Virus: $F (1, 523) = 1.753$, $p=0.1860$<br>Sex: $F (1, 523) = 0.03447$, $p=0.8528$<br>**Interaction: $F (1, 523) = 6.546$, $p=0.0108$*** | Sidak’s multiple comparisons test | **Male, EGFP vs EGFP Cre, $p=0.0449$*;** |
| **S1A** | $Bcan^{PVKO}$ Male Sucrose DID | Two-way RM ANOVA (Genotype x Time) | Genotype: $F(1,13) = 0.1706$, $p = 0.6863$<br>Time: $F(1.453,18.88) = 0.4748$, $p = 0.5692$<br>Interaction: $F(1.453,18.88) = 0.9742$, $p = 0.3695$ | Not performed | N/A |
| **S1B** | $Bcan^{PVKO}$ Male Sucrose+quinine (consumption) | Two-way ANOVA (Genotype x Concentration) | Genotype: $F (1, 65) = 0.1080$, $p=0.7435$<br>**Concentration: $F (4, 65) = 4.237$, **$p=0.0041$**<br>Interaction: $F (4, 65) = 0.4228$, $p=0.7916$ | Not performed | N/A |
| **S1C** | $Bcan^{PVKO}$ Male Sucrose+quinine (preference) | Two-way ANOVA (Genotype x Concentration) | Genotype: $F (1, 65) = 0.3716$, $p=0.5442$<br>**Concentration: $F (4, 65) = 6.230$, $p=0.0003$**<br>Interaction: $F (4, 65) = 0.4068$, $p=0.8031$ | Not performed | N/A |

| | | | | | |
|---|---|---|---|---|---|
| **S1D** | $Bcan^{PVKO}$ Male Sucrose+quinine (total fluid) | Two-way ANOVA (Genotype x Concentration) | Genotype: $F (1, 65) = 0.8801$, $p=0.3516$<br>Concentration: $F (4, 65) = 1.616$, $p=0.1809$<br>Interaction: $F (4, 65) = 0.7044$, $p=0.5918$ | Not performed | N/A |
| **S1E** | $Bcan^{PVKO}$ Male water+quinine (consumption) | Two-way ANOVA (Genotype x Concentration) | Genotype: $F (1, 90) = 0.06251$, $p=0.8031$<br>**Concentration: $F (4, 90) = 48.73$, $p<0.0001$****<br>Interaction: $F (4, 90) = 0.1459$, $p=0.9644$ | Not performed | N/A |
| **S1F** | $Bcan^{PVKO}$ Male water+quinine preference | Two-way RM ANOVA (Genotype x Concentration) | Genotype: $F (1, 90) = 0.8181$, $p=0.3681$<br>**Concentration: $F (4, 90) = 43.68$, $p<0.0001^{****}$**<br>Interaction: $F (4, 90) = 0.5569$, $p=0.6945$ | Not performed | N/A |
| **S1G** | $Bcan^{PVKO}$ Male water+quinine (total fluid) | Two-way ANOVA (Genotype x Concentration) | **Genotype: $F(1,90) = 5.718$, $p = 0.0189$**<br>**Concentration: $F(4,90) = 4.404$, $p = 0.0027$**<br>Interaction: $F(4,90) = 0.5321$, $p = 0.7125$ | Not performed | N/A |
| **S1H** | $Bcan^{PVKO}$ Female water+quinine (consumption) | Two-way ANOVA (Genotype x Concentration) | **Genotype: $F (1,55) = 10.17$, $p = 0.0024$**<br>**Concentration: $F (4,55) = 16.35$, $p<0.0001$ $****$**<br>Interaction: $F (4,55) = 0.3393$, $p = 0.8503$ | Not performed | N/A |
| **S1I** | $Bcan^{PVKO}$ Female water+quinine (preference) | Two-way RM ANOVA (Genotype x Concentration) | **Genotype: $F (1,55) = 7.902$, $p = 0.0068$**<br>**Concentration: $F (4,55) = 7.865$, $p < 0.0001$ $****$**<br>Interaction: $F (4,55) = 0.5171$, $p = 0.7235$ | Not performed | N/A |

| | | | | | |
|---|---|---|---|---|---|
| **S1J** | $Bcan^{PVKO}$ Female water+quinine (total fluid) | Two-way RM ANOVA (Genotype x Concentration) | Genotype: $F(1,55) = 1.23$, $p = 0.2722$<br>**Concentration: $F(4,55) = 3.525$, $p = 0.0124$**<br>Interaction: $F(4,55) = 0.6615$, $p = 0.6214$ | Not performed | N/A |
| **S1K** | $Bcan^{PVKO}$ Male locomotor activity | Unpaired t-test | $t = 1.121$, $df = 18$, $p = 0.277$ | N/A | N/A |
| **S1L** | $Bcan^{PVKO}$ Male L/D box time spent in dark chamber | Unpaired t-test | $t = 0.7832$, $df = 18$, $p = 0.4437$ | N/A | N/A |
| **S2B** | $Bcan^{aKO}$ western blot | Two-way ANOVA (Genotype x Sex) | **Genotype: $F(1,7) = 12.35$, $p = 0.0098$**<br>Sex: $F(1,7) = 1.094$, $p = 0.3304$<br>Interaction: $F(1,7) = 1.082$, $p = 0.3327$ | Not performed | N/A |
| **S3A** | $Bcan^{PVKO}$ ethanol-naïve male dHPC PV cell count | Unpaired t-test | $t = 0.0445$, $df = 7$, $p = 0.9658$ | N/A | N/A |
| **S3B** | $Bcan^{PVKO}$ ethanol naïve male dHPC WFA count | Unpaired t-test | $t = 0.4857$, $df = 7$, $p = 0.642$ | N/A | N/A |
| **S3C** | $Bcan^{PVKO}$ ethanol naïve male dHPC PV intensity (per mouse) | Unpaired t-test | **$t = 6.090$, $df = 7$, $p = 0.0005$ ***** | N/A | N/A |
| **S3D** | $Bcan^{PVKO}$ ethanol naïve male dHPC PV intensity (per cell) | Unpaired t-test | **$t=17.47$, $df=1251$, $p < 0.0001$****** | N/A | N/A |

| | | | | | |
|---|---|---|---|---|---|
| **S3E** | $Bcan^{PVKO}$ ethanol naïve male dHPC WFA intensity on PV+ cells (per mouse) | Unpaired t-test | $t=1.160$, $df=7$, $p = 0.2842$ | N/A | N/A |
| **S3F** | $Bcan^{PVKO}$ ethanol naïve male dHPC WFA intensity on PV+ cells (per cell) | Unpaired t-test | $t=1.494$, $df=934$, $p = 0.1356$ | N/A | N/A |
| **S3G** | $Bcan^{PVKO}$ ethanol naïve male dHPC, % of PV+ cells that are WFA+ | Unpaired t-test | **$t = 2.500$, $df = 7$, $p = 0.041$ *** | N/A | N/A |
| **S3H** | $Bcan^{PVKO}$ ethanol naïve female dHPC PV cell count | Unpaired t-test | $t = 0.8312$, $df = 7$, $p = 0.4333$ | N/A | N/A |
| **S3I** | $Bcan^{PVKO}$ ethanol naïve female dHPC WFA count | Unpaired t-test | $t = 0.3222$, $df = 7$, $p = 0.7567$ | N/A | N/A |
| **S3J** | $Bcan^{PVKO}$ ethanol naïve female dHPC PV intensity (per mouse) | Unpaired t-test | **$t = 4.012$, $df = 7$, $p = 0.0051$ **** | N/A | N/A |
| **S3K** | $Bcan^{PVKO}$ ethanol naïve female dHPC PV intensity (per cell) | Unpaired t-test | **$t=10.82$, $df=917$, $p< 0.0001$****** | N/A | N/A |
| **S3L** | $Bcan^{PVKO}$ ethanol naïve female dHPC WFA intensity on PV+ cells (per mouse) | Unpaired t-test | $t=1.496$, $df=7$, $p = 0.1784$ | N/A | N/A |

| | | | | | |
|---|---|---|---|---|---|
| **S3M** | $Bcan^{PVKO}$ ethanol naïve female dHPC WFA intensity on PV+ cells (per cell) | Unpaired t-test | **t=2.024, df=649, p = 0.0434*** | N/A | N/A |
| **S3N** | $Bcan^{PVKO}$ ethanol naïve female dHPC, % of PV+ cells that are WFA+ | Unpaired t-test | t = 1.326, df = 7, p = 0.2264 | N/A | N/A |
| **S3O** | $Bcan^{PVKO}$ post-ethanol AIC PV cell count | Unpaired t-test | t = 1.542, df = 3.296, p = 0.2128 | N/A | N/A |
| **S3P** | $Bcan^{PVKO}$ post-ethanol male AIC WFA count | Unpaired t-test | t = 1.692, df = 2.552, p = 0.205 | N/A | N/A |
| **S3Q** | $Bcan^{PVKO}$ post-ethanol male AIC PV intensity (per mouse) | Unpaired t-test | **t = 2.925, df = 4.993, p = 0.0329*** | N/A | N/A |
| **S3R** | $Bcan^{PVKO}$ post-ethanol male AIC PV intensity (per cell) | Unpaired t-test | **t=4.707, df=292.4, p < 0.0001****** | N/A | N/A |
| **S3S** | $Bcan^{PVKO}$ post-ethanol male AIC WFA intensity on PV+ cells (per mouse) | Unpaired t-test | t=0.05553, df=4.028, p = 0.9584 | N/A | N/A |
| **S3T** | $Bcan^{PVKO}$ post-ethanol male AIC WFA intensity on PV+ cells (per cell) | Unpaired t-test | t=0.9787, df=186.0, p = 0.3290 | N/A | N/A |

| | | | | | |
|---|---|---|---|---|---|
| **S3U** | $Bcan^{PVKO}$ post-ethanol male AIC, % of PV+ cells that are WFA+ | Unpaired t-test | $t=0.5413$, $df=3.285$, $p = 0.6229$ | N/A | N/A |
| **S4A** | $Bcan^{AICKO}$ male water+quinine (consumption) | Two-way ANOVA (Virus x Concentration) | Virus: $F (1, 45) = 0.04532$, $p=0.8324$<br>**Concentration: $F (4, 45) = 4.542$, $p=0.0036$****<br>Interaction: $F (4, 45) = 0.7055$, $p=0.5924$ | Not performed | N/A |
| **S4B** | $Bcan^{AICKO}$ male water+quinine (preference) | Two-way ANOVA (virus x Concentration) | Virus: $F (1, 45) = 0.4173$, $p=0.5216$<br>**Concentration: $F (4, 45) = 2.932$, $p=0.0308$***<br>Interaction: $F (4, 45) = 1.686$, $p=0.1698$ | Not performed | N/A |
| **S4C** | $Bcan^{AICKO}$ male water+quinine (total fluid) | Two-way ANOVA (Virus x Concentration) | Virus: $F (1, 45) = 0.05792$, $p=0.8109$<br>Concentration: $F (4, 45) = 1.111$, $p=0.3630$<br>Interaction: $F (4, 45) = 0.5568$, $p=0.6951$ | Not performed | N/A |
| **S4D** | $Bcan^{AICKO}$ female water+quinine (consumption) | Two-way ANOVA (Virus x Concentration) | Virus: $F (1, 60) = 0.04023$, $p=0.8417$<br>**Concentration: $F (4, 60) = 4.541$, $p=0.0029^{**}$**<br>Interaction: $F (4, 60) = 0.8795$, $p=0.4817$ | Not performed | N/A |
| **S4E** | $Bcan^{AICKO}$ female water+quinine (preference) | Two-way ANOVA (Virus x Concentration) | Virus: $F (1, 60) = 0.07935$, $p=0.7791$<br>**Concentration: $F (4, 60) = 5.422$, $p=0.0009^{***}$**<br>Interaction: $F (4, 60) = 0.3920$, $p=0.8135$ | Not performed | N/A |

| | | | | | |
|---|---|---|---|---|---|
| **S4F** | $Bcan^{AICKO}$ female water+quinine (total fluid) | Two-way ANOVA (Virus x Concentration) | Virus: $F (1, 60) = 3.132$, $p=0.0818$<br>Concentration: $F (4, 60) = 0.9824$, $p=0.4241$<br>Interaction: $F (4, 60) = 1.418$, $p=0.2388$ | Not performed | N/A |
| **S5A** | $Bcan^{AICKO}$, PV cell count | Two-way ANOVA (Virus x Sex) | Virus: $F(1,14) = 0.8286$, $p = 0.3781$<br>Sex: $F(1,14) = 0.1765$, $p = 0.6808$<br>Interaction: $F(1,14) = 0.086$, $p = 0.7742$ | Not performed | N/A |
| **S5B** | $Bcan^{AICKO}$ WFA Count | Two-way ANOVA (Virus x Sex) | Virus: $F(1,14) = 0.7717$, $p = 0.3945$<br>Sex: $F(1,14) = 4.541$, $p = 0.0513$<br>Interaction: $F(1,14) = 1.155$, $p = 0.3007$ | Not performed | N/A |
| **S4C** | $Bcan^{AICKO}$, % PV Cells that are WFA+ | Two-way ANOVA (Virus x Sex) | Virus: $F(1,14) = 0.0468$, $p = 0.8318$<br>Sex: $F(1,14) = 0.2821$, $p = 0.7314$<br>Interaction: $F(1,14) = 3.171$, $p = 0.0983$ | Not performed | N/A |

### SUPPLEMENTARY FIGURES

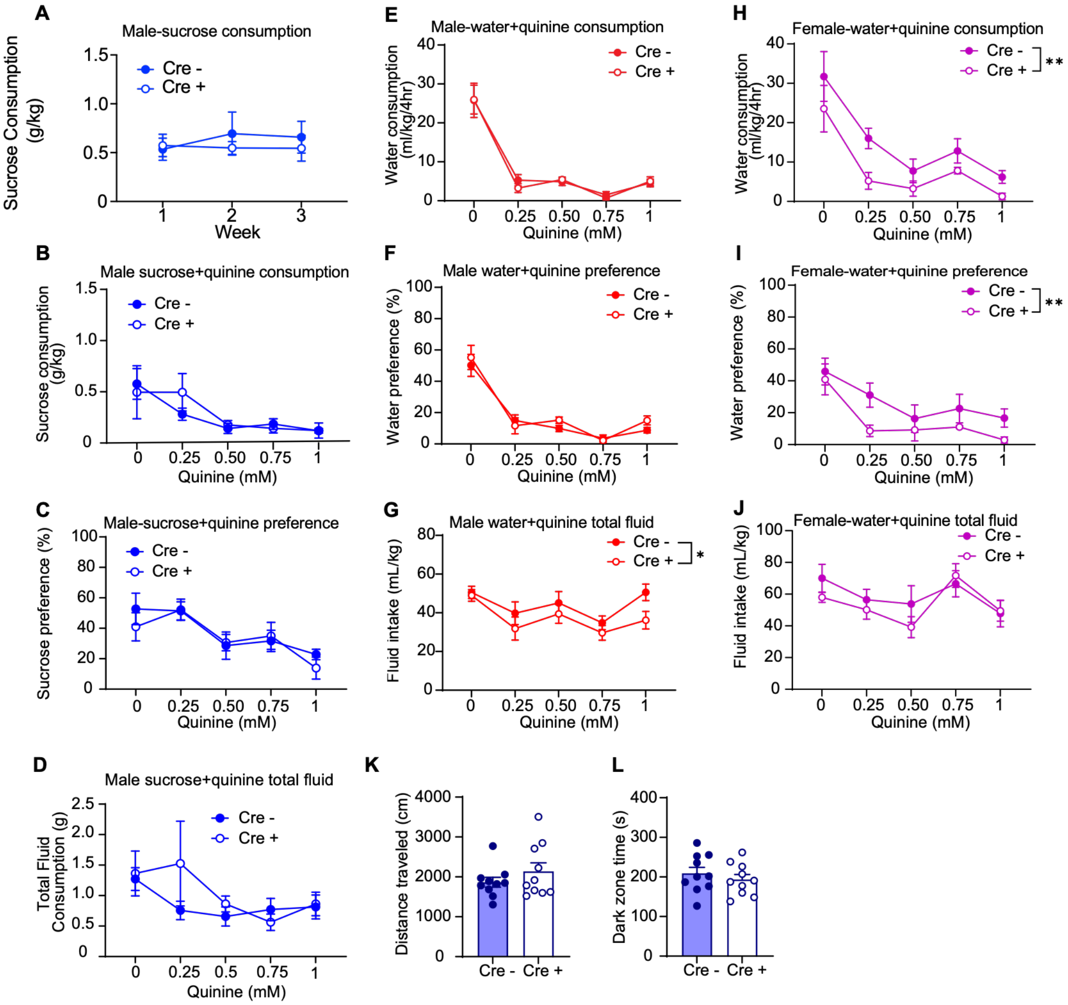

**Figure S1. *Bcan* knockout in PV neurons does not impact sucrose+quinine or water+quinine consumption, locomotor activity, or anxiety-like behavior in male mice, but reduces water+quinine consumption in female mice.** (**A-D**) Male *Bcan* floxed (Cre-, n=7) and *Pvalb*-IRES-Cre; *Bcan* floxed ($Bcan^{PVKO}$, Cre +, n=8) mice underwent 3 weeks of one-bottle drinking in the dark (DID) for 2% sucrose followed by 5 days of two-bottle choice for quinine-adulterated sucrose in the $4^{th}$ week. (**A**) Average weekly sucrose consumption per session (g/kg/4h) during DID. (**B**) Quinine-adulterated sucrose consumption (g/kg/4 h). (**C**) Quinine-adulterated sucrose preference (%). (**D**) Total fluid intake (ml) during quinine-adulterated sucrose sessions. (**E-J**) Water drinking in male (n=10 Cre- and 10 Cre +) and female (n=6 Cre- and 7 Cre +) mice during two-bottle choice for quinine-adulterated water. (**E**) Male water+quinine consumption (ml/kg/ 4h). (**F**) Male water+quinine preference (%). (**G**) Male water+quinine total fluid (ml/kg). *main genotype effect by two-way ANOVA, $F_{(1, 90)} = 5.718$, $p = 0.0189$. (**H**) Female water+quinine consumption (ml/kg). **main genotype effect by two-way ANOVA, $F_{(1, 55)} = 10.17$, $p = 0.0024$ (**I**) Female water+quinine preference (%), **main genotype effect by two-way ANOVA, $F_{(1, 55)} = 7.902$, $p = 0.0068$. (**J**) Female water+quinine total fluid (ml/kg). (**K)** Locomotor activity in an open field box (total distance traveled in cm), n=10 Cre- and 10 Cre+ males (**L**) time spent in the dark zone (s) during the light-dark box procedure, n=10 Cre- and 10 Cre+ males. Data are shown as mean +/- SEM.

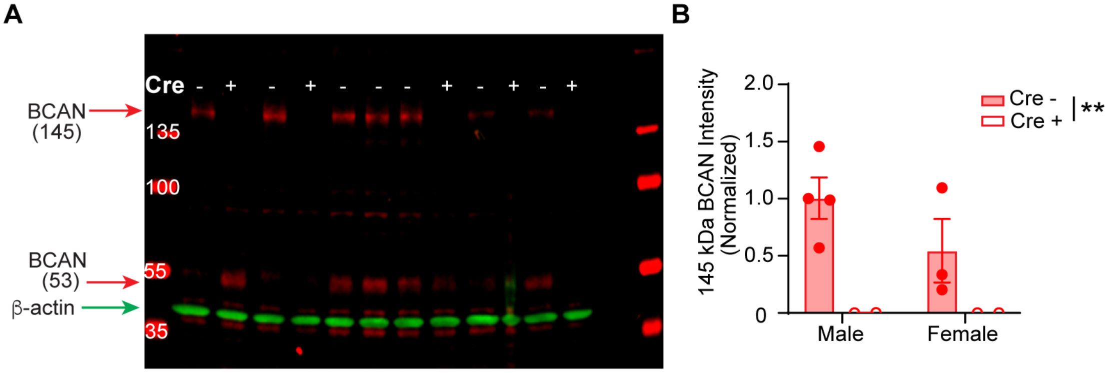

**Figure S2. Validation of *Bcan* astrocyte knockout.** (**A**) Western blot of cortical protein lysates from *Bcan* floxed (Cre-) and *Aldh1l1*-Cre/ERT2; *Bcan* floxed (Cre +) mice. BCAN 145 and 53 kDa isoforms are in red and β-actin (loading control) is in green. Note the absence of BCAN 145 from the Cre + mice. In one Cre + mice, there was a truncated ~53 kDa band that may have arisen from alternative splicing. (**B**) Quantification of BCAN 145 kDa protein. **main genotype effect by two-way ANOVA, $F_{(1, 7)} = 12.35$, $p = 0.0098$.

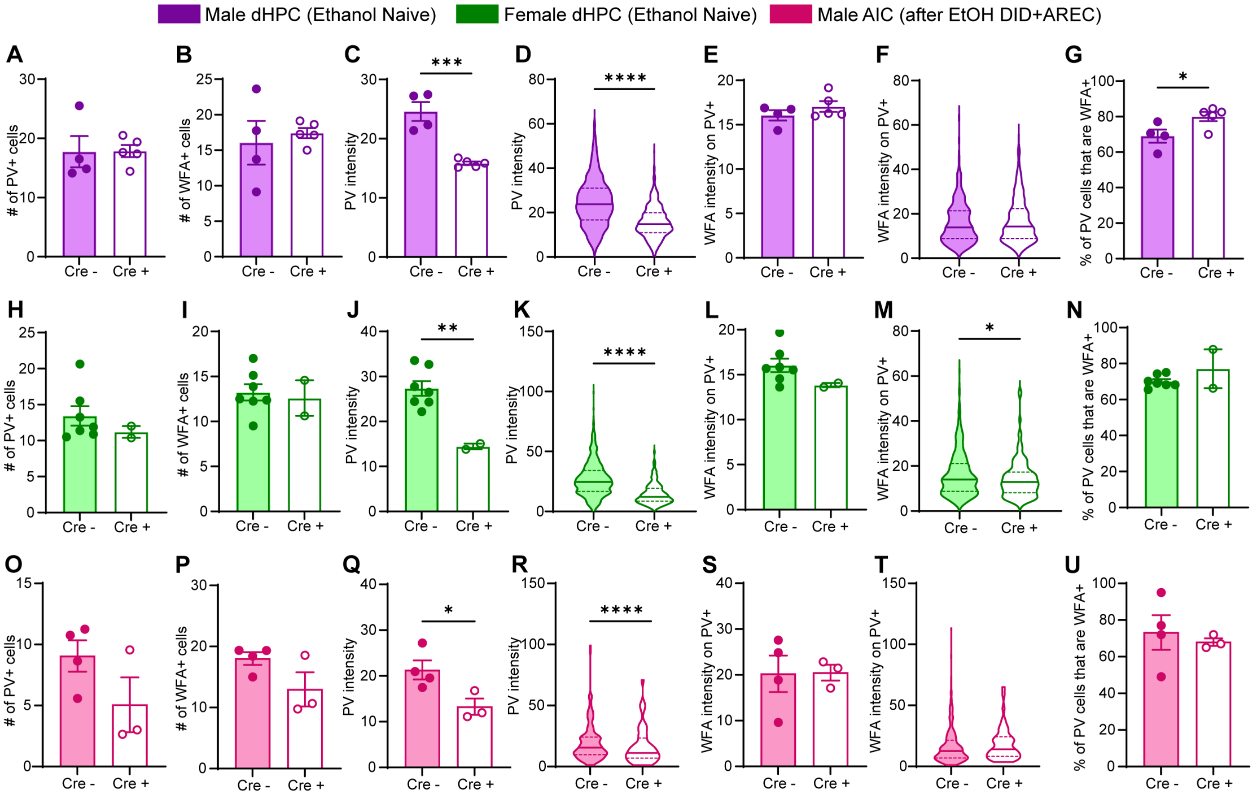

**Figure S3. Reduced PV immunoreactivity in the dorsal hippocampus CA1 region (dHPC) of ethanol naïve and AIC of ethanol-exposed *Bcan*$^{PVKO}$ mice.** (**A-G**) Quantification of WFA and PV staining in dHPC of ethanol naïve male Cre- (n=4) and Cre + (n=5) mice. (**H-N**) Quantification of WFA and PV staining in dHPC of ethanol naïve female Cre- (n=7) and Cre + (n=2) mice. (**O-U**). Quantification of WFA and PV staining in the AIC of Cre- (n=4) and Cre+ (n=3) male mice after completing ethanol consumption testing. (**A, F, K**) PV+ cell counts. (**B, G, L**) WFA+ cell counts. (**C, H, M**) PV intensity. (**D, I, N**) WFA intensity. (**E, J, O**) Percent of PV+ cells that were also WFA+. Data presented as mean +/- SEM, except violin plots show median and quartiles. (**C**) ***$p = 0.0005$, $t = 6.090$, $df = 7$. (**D**) ****$p < 0.0001$, $t=17.47$, $df=1251$. (**G**) *$p = 0.041$, $t = 2.500$, $df = 7$. (**J**) **$p = 0.0051$, $t = 4.012$, $df = 7$. (**K**) ****$p< 0.0001$, $t=10.82$, $df=917$. (**M**) *$p = 0.0434$, $t=2.024$, $df=649$. (**Q**) *$p = 0.0329$, $t = 2.925$, $df = 4.993$. (**R**) ****$p < 0.0001$, $t=4.707$, $df=292.4$.

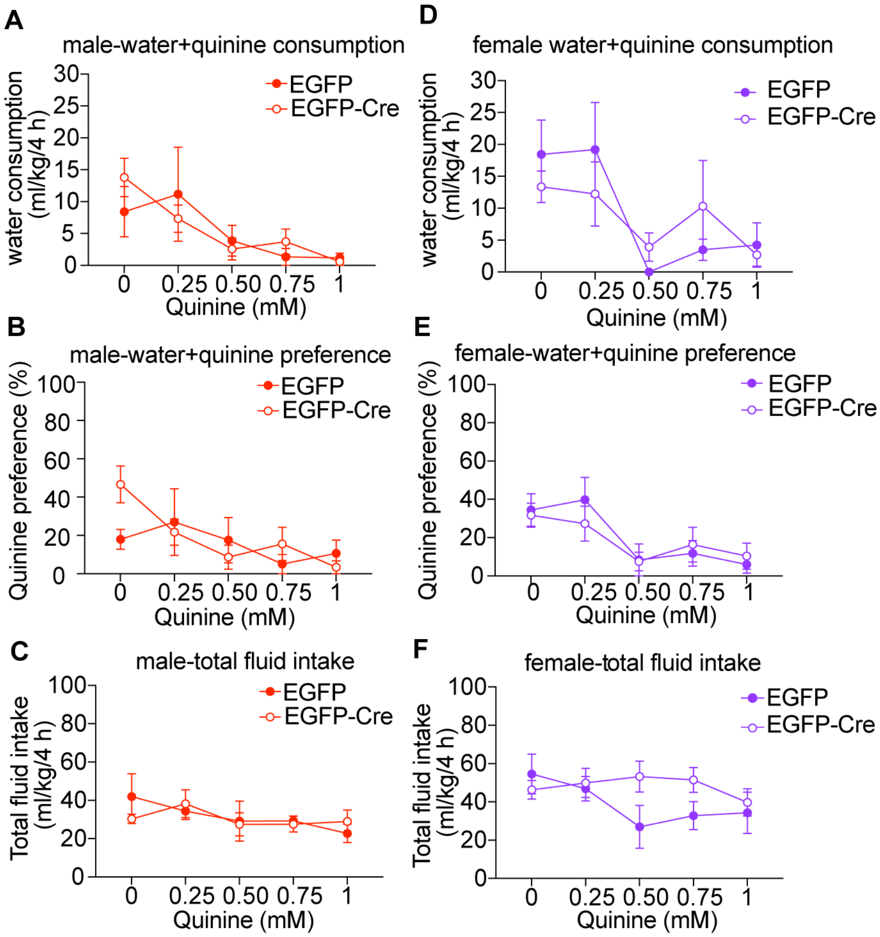

**Figure S4. *Bcan* knockout in AIC neurons does not affect water+quinine consumption.** *Bcan* floxed mice were injected with AAV5-hSyn-EGFP (EGFP, n=5 males and 6 females) or AAV5-hSyn-EGFP-Cre (EGFP-Cre, n=6 males and 8 females) virus into the AIC. Three weeks after injection, mice were tested for two-bottle choice water+quinine consumption. (**A**) Male water+quinine consumption (ml/kg/4 h). (**B**) Male water+quinine preference (%). (**C**) Male total fluid intake (ml/kg/4 h). (**D**) Female water+quinine consumption (ml/kg/4 h). (**E**) Female water+quinine preference (%). (**F**) Female total fluid intake (ml/kg/4 h).

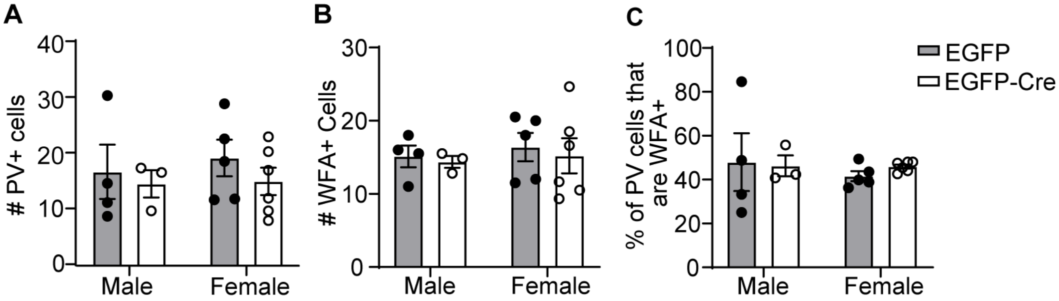

**Figure S5. *Bcan* knockout in AIC neurons does not affect PV+ and WFA+ cell counts.** *Bcan* floxed mice were injected with AAV5-hSyn-EGFP or AAV5-hSyn-EGFP-Cre virus into the AIC. Three weeks after injection, they were tested for one-bottle DID for 3 weeks, followed by two-bottle choice for quinine-adulterated ethanol (AREC) for 5 days. After ethanol consumption tests, fluorescence immunostaining was performed to check injection sites and measure PV+ and WFA+ cells (n=4 male EGFP, 3 male EGFP-Cre, 5 female EGFP, and 6 female EGFP-Cre). (**A**) Average number of PV+ cells/image. (**B**) Average number of WFA+ cells/image. (**C**) % of PV+ cells that were WFA+.
